# The Impact of Highly Effective Modulator Therapies on the ABCG5 ABCG8 Sterol Transporter and Hepatobiliary Function

**DOI:** 10.64898/2026.11.26.769199

**Authors:** Meredith G. Campbell, Isha Chauhan, Brittney Poole, Rachel Hutchinson, Victoria Noffsinger, Rachael A. Morgan, Nga H. Nguyen, Jeffrey L. Brodsky, Garrett Anspach, Sehyung Park, Robert N. Helsley, Gregory A. Graf

## Abstract

Sitosterolemia (STSL) is a monogenic, recessive disorder characterized by the accumulation of xenosterols in plasma and tissues. STSL is caused by mutations in either *ABCG5* or *ABCG8*, genes that encode ABC half-transporters that form an obligate heterodimer (G5G8) that opposes sterol absorption and promotes biliary cholesterol secretion in the small intestine and liver, respectively. Like STSL, Cystic Fibrosis (CF) is caused by mutations in an ABC transporter, the CF transmembrane conductance regulator (CFTR, ABCC7). Highly Effective Modulator Therapies (HEMT) are small molecule drugs used in combination to treat CF. HEMT modulate additional ABC transporters, suggesting they may interact with G5G8 to alter wild-type or mutant protein function. We established human hepatocyte cell lines expressing ABCG5 and ABCG8 and tested the effect of HEMT independently and in combination on G5G8 protein abundance, localization, and maturation. HEMT increase G5G8 abundance, induce the appearance of a high-molecular weight form of ABCG5, and redistribute ABCG8 intracellularly in cultured hepatocytes. However, HEMT failed to rescue maturation of STSL-causing mutants of either *ABCG5* or *ABCG8 in vitro*. Finally, we examined the effect of HEMT on G5G8 and biliary cholesterol secretion in mice. In contrast to cultured hepatocytes, HEMT reduced Abcg5 and Abcg8 protein and biliary lipid secretion. HEMT treatment also promoted hepatic triglyceride accumulation and the expression of collagens, suggesting that HEMT may contribute to CF with Hepatobiliary Involvement (CFHBI) in patients.

## Introduction

Sitosterolemia (STSL, OMIM: #210250, #618666) is a rare monogenic, recessive disorder characterized by the accumulation of dietary xenosterols in plasma and tissues and is caused by mutations in either *ABCG5* or *ABCG8* (1–3). STSL has a complex and variable clinical presentation with shared features of Familial Hypercholesterolemia (FH) including elevated plasma cholesterol and the presence of tendinous and tuberous xanthomas. However, STSL can be distinguished from FH by its recessive genetics, thrombocytopenia, and hemolytic episodes (4). Further, not all STSL patients present with elevated plasma cholesterol. Chromatography instrumentation and methods required to detect xenosterol levels are not commonly present in clinical diagnostic laboratories. Consequently, STSL is difficult to diagnose and is thought to be underdiagnosed. Consistent with this idea, the sum of the allelic frequencies for known and predicted loss of function (LoF) alleles in *ABCG5 ABCG8* catalogued in ClinVar suggest an incidence rate significantly greater than previously thought and may be as high as 1:200,000 individuals (4). STSL is clinically managed with the sterol absorption inhibitor ezetimibe. While ezetimibe provides clinical benefit, plasma phytosterols remain elevated at levels that are 10-fold of those found in unaffected individuals in 10- and 20-year follow-up studies (5, 6).

*ABCG5 ABCG8* is a member of a large family of ATP-fueled transporters consisting of 7 known subfamilies in mammals (7). The canonical function of ABC transporters is to mediate the transfer of ions, lipids, nutrients, xenobiotics, and peptides across cellular membranes. Functional ABC transporters contain 2 transmembrane domains (TMDs) and 2 nucleotide-binding domains (NBDs) that hydrolyze ATP to facilitate solute transport. ABCG5 (G5) and ABCG8 (G8) are half transporters that contain a single TMD and NBD and therefore require heterodimerization to form a functional transporter. When expressed alone, G5 and G8 monomers are retained within the endoplasmic reticulum (ER). When co-expressed, G5 and G8 heterodimerize (G5G8), traffic to the apical surface of hepatocytes and enterocytes, and promote biliary sterol secretion and oppose sterol absorption, respectively (8, 9). Like many ABC transporters, ABCG5 and ABCG8 are N-glycosylated and utilize the Calnexin/Calreticulin system for folding and dimerization (9, 10). Modifications to their glycans and reduced electrophoretic mobility in SDS-PAGE can be utilized as a bioassay for G5G8 maturation as they transit the Golgi apparatus en route to the cell surface. However, intracellular pools of mature ABCs have been reported for some surface transporters and subcellular localization methods are required to confirm proper targeting (11–14).

The expression of G5G8 is limited to the liver and intestine (2). While G5G8 mediates biliary secretion of many sterols, intestinal expression of G5G8 is sufficient to oppose the accumulation of dietary xenosterols and prevent experimental sitosterolemia (15, 16). In the liver, G5G8 mediates the final step in the reverse cholesterol transport (RCT) pathway, accounts for 80% of biliary cholesterol secretion, and is indispensable in opposing the accumulation of dietary cholesterol (17, 18). Hepatic G5G8 activity is dependent on the formation of bile acid micelles within the canalicular space and the activity of the bile salt export protein (BSEP, ABCB11) and the multidrug resistance protein 2/3 (MDR2/3, ABCB4)(19). *ABCG5* and *ABCG8* are encoded on opposite strands on chromosome 2p21, share an intergenic promoter, and are co-regulated by liver X receptors (LXRα and β, *NR1H3* and *NR1H2*) and farnesoid X receptor (FXR, *NR1H4*) (20–23). LXR and FXR also transcriptionally regulate ABCB11 expression in response to alterations to hepatic levels of cholesterol and bile acids to modulate biliary lipid secretion and maintain hepatic and whole-body lipid homeostasis (24, 25). Beyond dyslipidemia, disruptions in biliary lipid secretion contribute to cholestatic liver disease, metabolic dysfunction-associated steatotic liver disease (MASLD), and other liver diseases (26, 27).

Disease-causing mutants of *ABCG5* and *ABCG8* are classified based on the molecular defect resulting in LoF (24). Class I mutants fail to produce protein due to nonsense, frameshift, or deletion mutations. Class II mutants are generally missense mutations that fail to heterodimerize and form a mature G5G8 complex. The most common disease-causing mutation in cystic fibrosis (CF) is a class II mutation in the cystic fibrosis transmembrane conductance regulator (CFTR, *ABCC7*). Homozygous carriers of the p.Phe508del (ΔF508) allele generate CFTR that fails to fold, mature, and reach the cell surface to support chloride and bicarbonate transport (28). The insufficient transport of these ions creates a thick, sticky mucus lining the luminal surface of the airway epithelium. The most affected organ in CF is the lung, where people with CF (PwCF) suffer from respiratory complications. HEMT are a series of small molecule drug combinations (Ivacaftor, Tezacaftor, and Elexacaftor; commonly abbreviated ETI) that enhance activity (potentiators) and/or facilitate maturation (correctors) of some disease-causing mutants of CFTR, including ΔF508 (29). Ivacaftor acts as a potentiator, Tezacaftor as a corrector, and Elexacaftor exhibits both activities (reviewed in (30)). HEMT have subsequently been shown to interact with additional ABCs *in vitro*, and have the potential to be used for other congenital disorders such as progressive familial intrahepatic cholestasis (PFIC3, *ABCB4*) and PFIC2 (*ABCB11*) (31–33). Other studies suggest that Ivacaftor, one of the drugs constituting HEMT may interact with breast cancer resistance protein (BCRP, ABCG2), but as an inhibitor (34). Given these observations, this study aims to determine if HEMT interact with G5G8, influence hepatobiliary lipid transport, and potentially rescue STSL-causing class II mutants of *ABCG5* or *ABCG8*.

## Results

### The effect of HEMT on G5G8 in cultured hepatocytes

We established human hepatocyte (HepG2) cell lines expressing a C-terminal myc-tagged human G5, human G8, or both transporters using lentiviral vectors (**Fig 1A**). When G5 and G8 are expressed alone, only an immature band can be observed near 63 kDa for both half-transporters. When the transporters are co-expressed, a mature band appears at ∼100 kDa for G5 and ∼85kDa for G8, consistent with previous studies that have evaluated heterodimer formation and the N-linked glycosylation in the extracellular domain during Golgi transit in cultured fibroblasts (9, 35). As with prior studies both *in vitro* and *in vivo*, the ratio of mature to the immature form of G8 is considerably greater than that of G5. We also observed a novel, high molecular weight (HMW) G5 band present at approximately 180 kDa. This form has not been previously observed *in vivo* or in cultured cells by our group. This suggests additional post-translational modifications, the formation of a homodimer, or G5 binding to another protein in HepG2 hepatocytes that is detergent resistant and has not been observed in heterologous systems such as CHO-K1 and rat hepatoma cells. CMV promoters were also used in these expression constructs and in which ABCG5 contains a C-terminal myc tag, suggesting that the appearance of the HMW form may be an artifact of overexpression or the presence of the epitope. To address this concern, we developed a doxycycline-inducible lentiviral vector harboring untagged ABCG5 and co-transformed HepG2 cells with the constitutively active ABCG8 vector (**Fig S1**). In the absence of doxycycline, G5 is not detectible and G8 is exclusively in the immature form. Maturation of G8 can be observed after two hours of induction and increases to its maximal level by 24 hours. The HMW form of G5 can also be observed at 24 hours indicating that the presence of this form is not simply due to expression levels or the presence of the epitope tag. The mature forms of G5 and G8 are only observed in cells expressing both transporters and co-expression is required for sterol transport (9). Therefore, all subsequent experiments were performed in cells expressing both ABCG5 and ABCG8.

**Figure 1:**
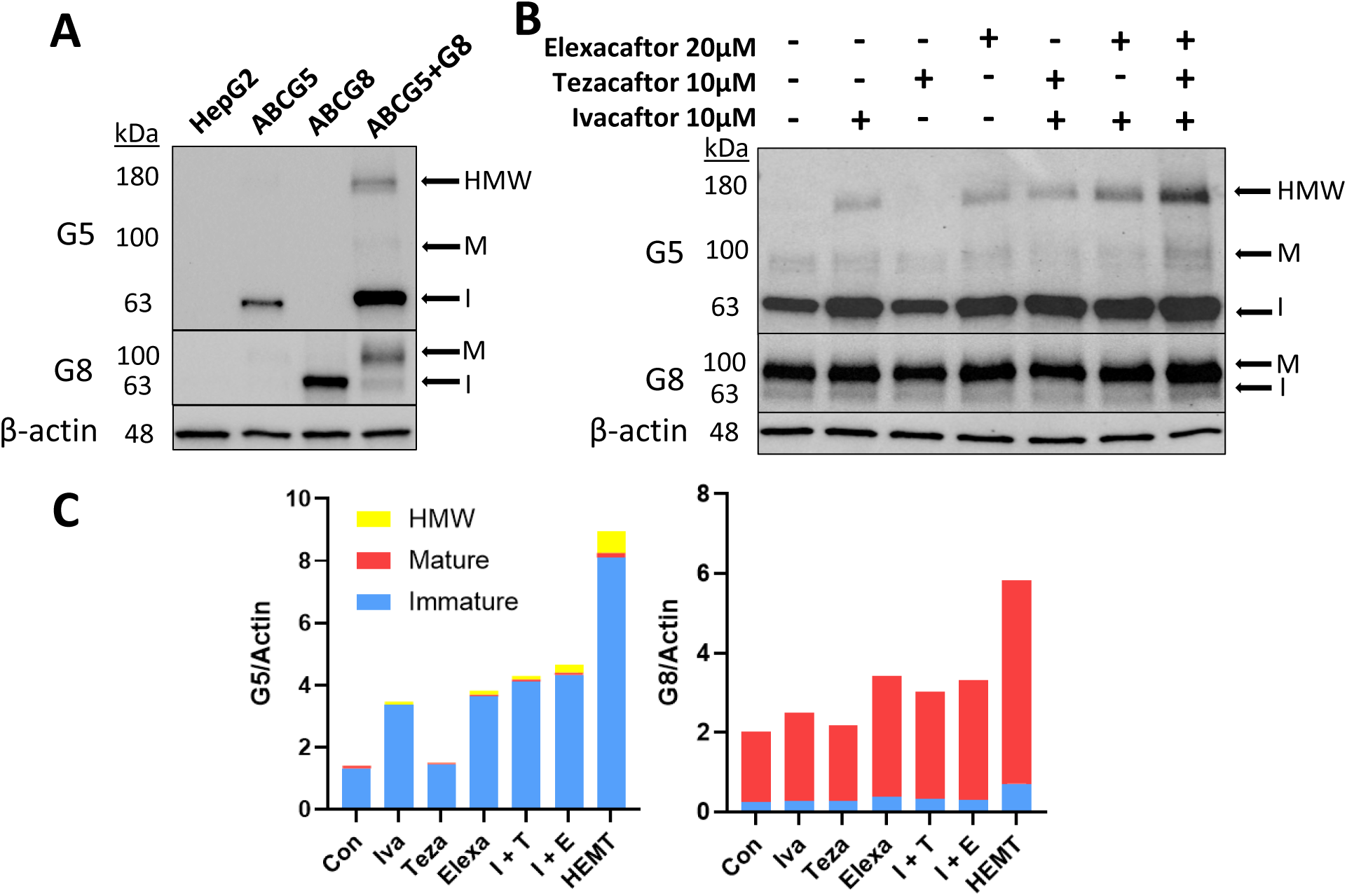
HEMT Treatment of HepG2 Hepatocytes Stably Expressing G5, G8, or G5G8. **A)** Establishment of stable cell lines using Lentiviral vectors in Human HepG2 Hepatocytes. Cell lines were transduced with viral particles encoding ABCG5, ABCG8, or both transporters. Cell lysates were prepared and analyzed by SDS PAGE and immunoblotting. Apparent molecular weights listed on the left side. Arrows indicate identification of the bands as either the immature (I), mature (M), or high molecular weight (HMW) forms of the transporters. β-actin was used as a loading control. **B)** HepG2 cells co-expressing G5 and G8 were treated with 10µM Ivacaftor, 10µM Tezacaftor, and 20µM of Elexacaftor independently or in all combinations (indicated by + or -) and were analyzed by SDS PAGE and immunoblotting. β-actin was used as a loading control. **C)** Quantification of G5 (immature, mature, and HMW) and G8 (immature and mature) bands from panel B normalized to β-actin.

Published reports on the impact of HEMT on ABC family members have largely been limited to Ivacaftor alone, but these drugs are more commonly prescribed in combination. To determine the potential impact of each of the modulators on G5G8, cells were treated with each compound individually or in all possible combinations. Drug concentrations were selected based on published reports of the use of Ivacaftor *in vitro* and the ratios found in the oral formulation of Trikafta used in the treatment of CF (10μM Ivacaftor, 10μM Tezacaftor, 20μM Elexacaftor). The impact of each modulator and their combinations on human G5 and G8 abundance and form were determined by SDS-PAGE and immunoblotting in our HepG2 system (**Fig 1B&C**). Ivacaftor and Elexacaftor alone increased total G5, with the greatest impact on the abundance of the immature and HMW forms, whereas Tezacaftor had no effect. Similar results were observed for G8, but with the impact notable for only the mature form and the effect size less than for G5. The effects of the Ivacaftor and Elexacaftor were not additive, but the inclusion of all three modulators further increased all forms of both proteins, despite the absence of an effect of Tezacaftor alone or in combination with each of the others.

We next sought to determine if HEMT might alter the localization of G5G8 in polarized hepatocytes. HepG2 cells expressing both G5 and G8 were cultured to polarity using Matrigel “sandwich” culture as described in the methods (**Fig 2**). Polarity can be visualized by the appearance of spherical structures formed between adjacent hepatocytes and labeled with an established apical surface marker such as aminopeptidase-N (APN, CD13). Following polarization, hepatocytes were treated with HEMT. Cells were probed for G8 and APN. G8 was chosen for localization studies because the majority of G8 is in the mature form, while signals for G5 favored the immature and HMW forms (**Fig 1**). In control cells, G8 (green) colocalizes with APN (red), consistent with trafficking of G5G8 to the apical, canalicular-like membrane. In HEMT treated cells, apical structures are observed but there is a redistribution of the G8 signal in punctate structures throughout the cell (**Fig 2**). While apical domains stained positively with APN, we also observed significant morphological changes in cells, suggesting that HEMT concentrations used caused some form of cellular stress or other non-specific effect. We therefore analyzed ER stress markers (GRP78, ATF4, ATF6) (**Fig S2**). GRP78 protein levels appeared to slightly increased, but did not reach statistical significance. Messenger RNA levels for GRP78 were also unaffected, but *ATF4* gene expression was significantly increased following HEMT treatment, suggesting induction of the unfolded protein response (**Fig S2A**) (36).

**Figure 2:**
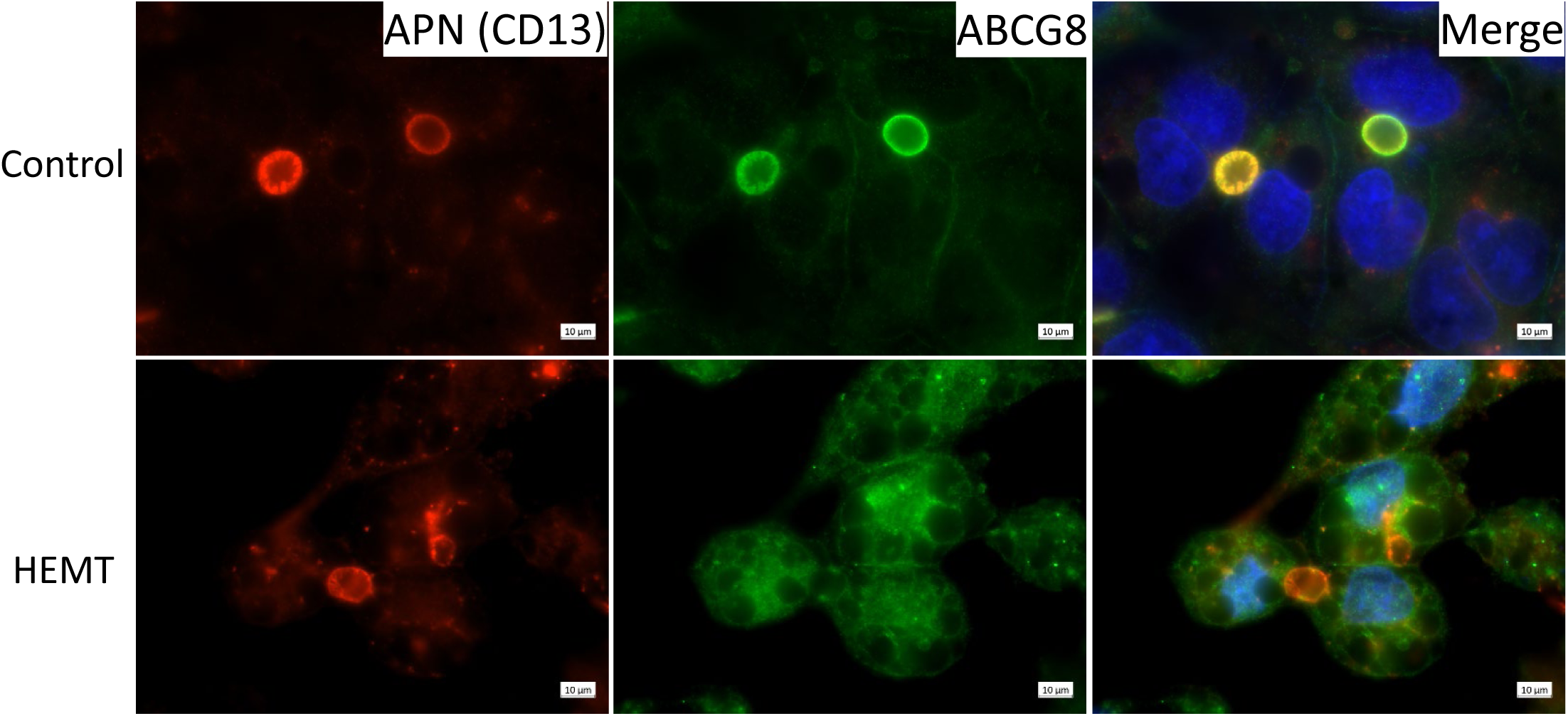
Localization of G8 in polarized HepG2 cells by Indirect Immunofluorescence Microscopy. Human HepG2 cells expressing G5G8 were polarized using Matrigel® in “sandwich” culture and treated with HEMT for 16 hours. Cells were probed for APN (red channel), and G8 (green channel), and mounted with DAPI (blue) to mark nuclei. A merged image is shown to the right.

We next conducted a dilution study to determine if the redistribution of G8 could be observed in the absence of morphological changes (**Fig 3**). ETI cocktail was prepared (10, 10, and 20 µM) and dilutions of ETI media prepared from 1:1.5 (6.7, 6.7, 13.3 μM) down to 1:8 (1.25, 1.25, 2.5 µM). The impact of ETI treatment on the abundance of total G5 was not observed below a 1:2 dilution (5, 5, 10 μM) (**Fig 3A**). Despite the absence of an effect on the abundance of G5, the redistribution of G8 signal was observed at dilutions of 1:2 and 1:4 (**Fig 3B**). At the lowest concentration of ETI tested, the localization of G8 was indistinguishable from control cells. Additionally, ER stress markers ATF4 and ATF6 decreased with decreasing concentrations of HEMT, suggesting that G8 redistribution is independent of cellular stress (**Fig S2B).**

**Figure 3:**
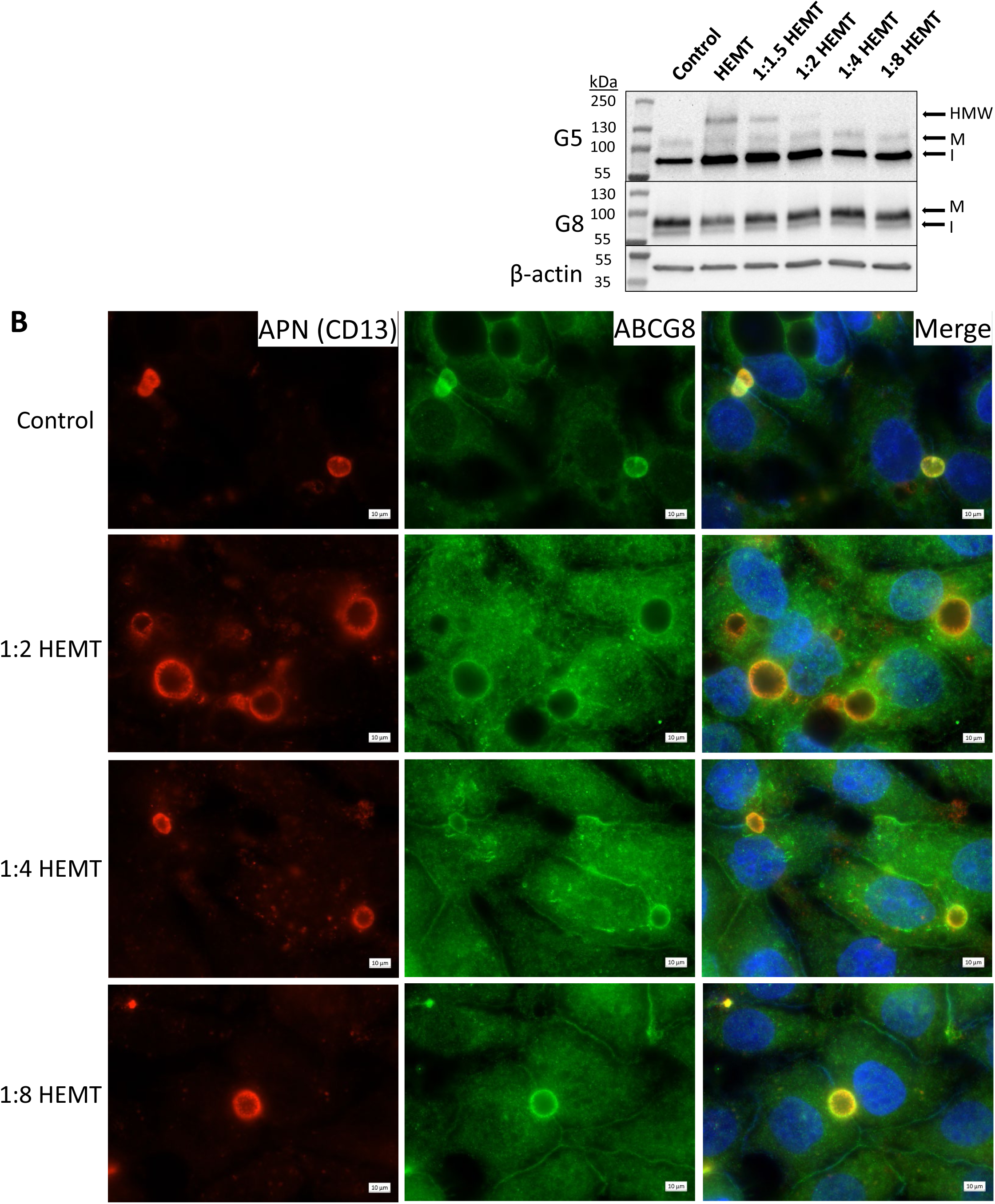
Dilution of HEMT on G5G8 abundance, maturation, form and localization. **A)** HepG2 cells were treated with dilutions of HEMT for 16 hours. Cell lysates were analyzed by SDS-PAGE and immunoblotting. **B)** HepG2 cells expressing G5G8 cultured to polarity, treated with diluted HEMT, and probed for APN (red channel), G8 (green channel), and mounted with DAPI (blue). Scale bar denotes 10µm.

### Class II mutants of ABCG5 ABCG8 and the potential impact of ETI

These data indicate that ETI alters the abundance and localization of the wild-type G5G8 transporter in cultured hepatocytes. We hypothesized that ETI might rescue some maturation-defective STSL-causing mutants of *ABCG5* or *ABCG8* as they do for other ABC transporters. At the time of the preparation of this manuscript, data curated in ClinVar identified 1029 and 1075 missense variants of *ABCG5* and *ABCG8*, respectively. The majority are of unknown significance, and most categorized as loss of function (LOF) alleles have not been clinically confirmed. Given the number of variants identified in the general population, we conducted *in silico* saturation mutagenesis for each transporter using Rhapsody, an interactive tool that integrates sequencing data with Protein Data Bank (PDB) structures to predict the likelihood of pathogenicity of missense variants (**Fig S3 & S4**) (37).

Based on this analysis, we compiled a current list of clinically confirmed STSL-causing LOF mutants and mapped them onto the G5G8 structure using Pymol (**Fig 4B**). Front and back poses are presented for G5G8. Features including the extracellular, TMD, and cytosolic domains are color coded for both G5 (gold, lime green, orange) and G8 (dark purple, red, cyan) in the G5G8 PDB (8CUB) structure (**Fig 4A**). Walker A (magenta) and Walker B (royal blue) motifs within the NBDs are also indicated. We then selected a subset of clinically established STSL-causing mutants in the cytosolic, transmembrane, and extracellular domains of both transporters and generated each by site-directed mutagenesis. HepG2 cells are not amenable to transient transfections; we therefore initially examined their ability to support maturation of the G5G8 complex by monitoring the maturation of their wild-type partner in HuH7 hepatocytes. For ABCG5, 5 of the 9 mutants failed to support maturation of ABCG8 (**Fig 5A**). Similarly, 9 of 13 mutants of ABCG8 failed to support maturation of ABCG5 identifying these as Class II mutants that are causative in STSL (**Fig 5B**). A few mutants displayed intermediate phenotypes and remain unclassified.

**Figure 4:**
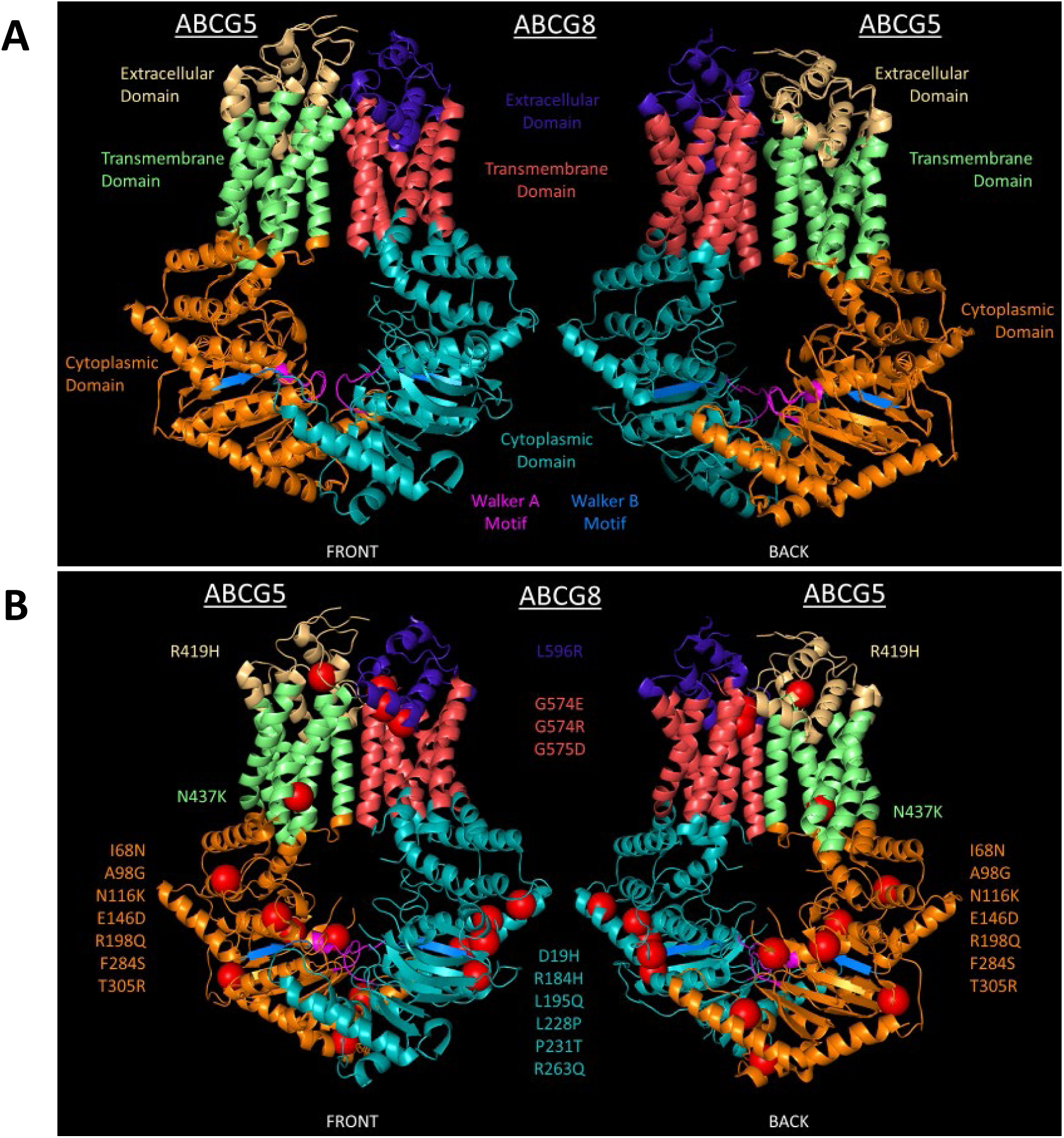
Domains of G5G8 and location of clinically-established sitosterolemia causing mutants in ABCG5 and ABCG8. **A)** PyMol structure developed from 8CUB PBD with key structural domains and motifs indicated by color. The front view is depicted on the left and the back view on the right. Extracellular domains are indicated in gold (G5) and dark purple (G8), TMDs are indicated in lime green (G5) and red (G8), and cytosolic domains are indicated in orange (G5) and cyan (G8). For both G5 and G8, Walker A motifs are colored magenta, and Walker B motifs are colored royal blue. **B)** Amino acid changes in G5G8 resulting from missense variants in *ABCG5* and *ABCG8* identified in clinically confirmed, sitosterolemics are indicted by red spheres. The domain in which each is located is indicated by text color.

**Figure 5:**
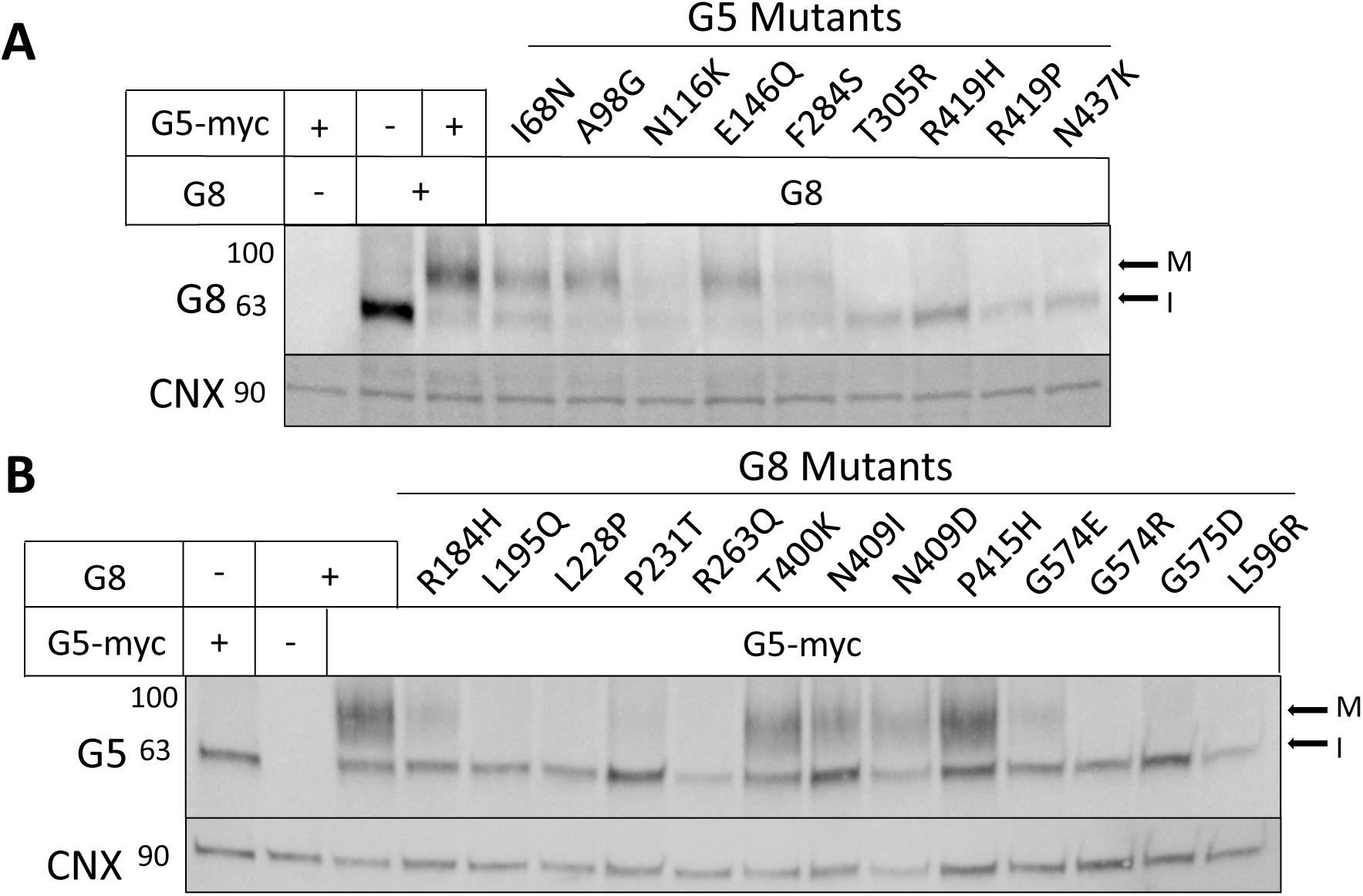
Identification of maturation-defective, Class II mutants of G5 and G8 in HuH7 Cells. **A)** Human HuH7 hepatocytes were transiently transfected with empty plasmids (-), and plasmids encoding wild-type G5-myc (+) or its indicated missense mutants and co-transfected with wild-type G8 (G8). The ability of wild-type G5 and its mutants to support maturation of the G5G8 transporter was assessed by the formation of mature G8 by SDS PAGE and immunoblotting. **B)** Human HuH7 hepatocytes were transiently transfected with empty plasmids (-), and plasmids encoding wild-type G8 (+) or its indicated missense mutants and co-transfected with wild-type G5-myc. The ability of wild-type G8 and its mutants to support maturation of the G5G8 transporter was assessed by the formation of mature G5-myc by SDS PAGE and immunoblotting.

Rescue of Class II mutants in ABC transporters is most commonly reported in HEK293 cells at the concentrations. Therefore, we transfected HEK cells with Class II mutants of ABCG5 (**Fig 6A**) and ABCG8 (**Fig 6B**) and examined the ability of ETI to support their maturation. Under these conditions HEMT treatment failed to support maturation of any of the tested Class II mutant tested.

**Figure 6:**
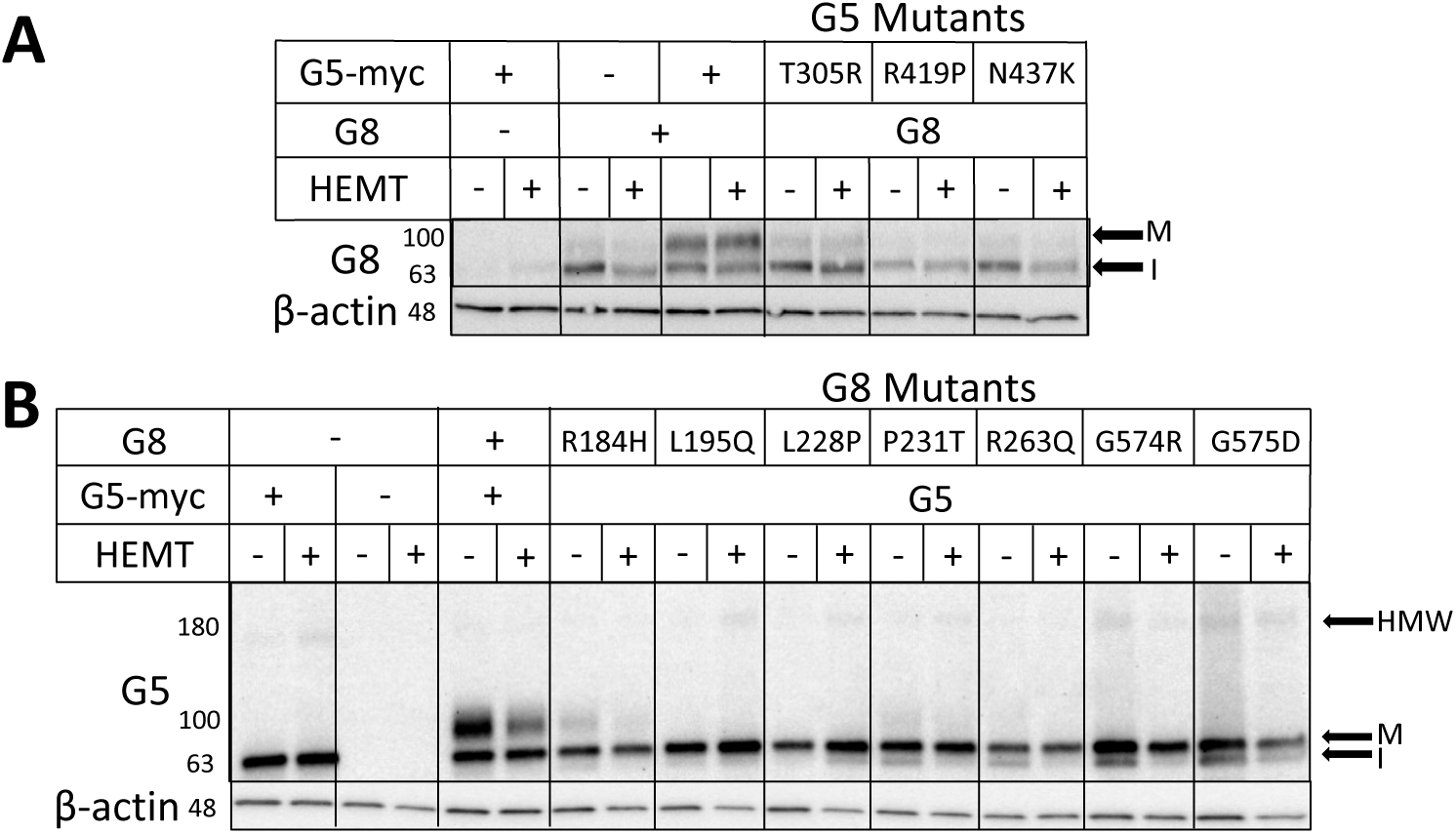
The effect of HEMT on maturation-defective, Class II mutants of G5 and G8 in HEK-293. **A)** HEK293 cells were seeded (Day 0), cultured overnight and transfected with empty plasmids (-), and plasmids encoding wild-type G5-myc (+) or its indicated Class II mutants and co-transfected with wild-type G8 (G8) on Day 1. Cells were treated with carrier or HEMT (ETI; 20, 10, 10 μM) in serum free media (Day 2) and cultured for 16 hours. Whole cell lysates were prepared (Day 3) and analyzed by SDS PAGE and immunoblotting. The ability of HEMT to promote maturation of the G5G8 transporter containing Class II G5 mutants was assessed by the formation of mature G8 by SDS PAGE and immunoblotting. **B)** Cells were cultured, transfected, and treated as in A to assess maturation of G5G8 containing G8 Class II mutants by the formation of mature G5-myc.

### Effect of HEMT on hepatobiliary lipid secretion

*In vitro* evidence failed to support a role for HEMT to facilitate maturation of STSL-causing Class II mutants of G5 or G8, but suggests that HEMT may alter the abundance and localization of native G5G8 in liver. Therefore, we extended our analysis to an *in vivo* model with wild-type (WT) C57B16/J female mice at 8 weeks of age. Mice were maintained on a Western-type diet (42% kCal fat, 0.2% cholesterol w/w) to promote G5G8-dependent biliary cholesterol secretion. Diets were initiated 7 days prior to HEMT treatment and throughout the remainder of the experiment. Mice were treated with HEMT calculated by allometric dosing via oral gavage for 5 days. On the final day of the experiment, basal bile and tissues were collected 4 hours following the final dose. Liver tissue homogenates were analyzed via SDS-PAGE and immunoblotting to assess G5G8 abundance and form (**Fig 7A**). Quantification of the immature and mature bands by densitometry revealed a 50% decrease in protein abundance for both total and mature G5 and G8 (**Fig 7B**). The HMW form of G5 was absent in either control or HEMT-treated mouse liver. The reduction in G5 and G8 in HEMT-treated mice was not associated with a reduction in mRNA expression of either transcript, which was modestly elevated (**Fig 7C**). In contrast, no effect of HEMT was observed in the proximal small intestine (**Fig 7D-E**). These data suggest that the HEMT negatively impact the production, maturation, or stability of the transporters expressed in the liver, but not the intestine.

**Figure 7:**
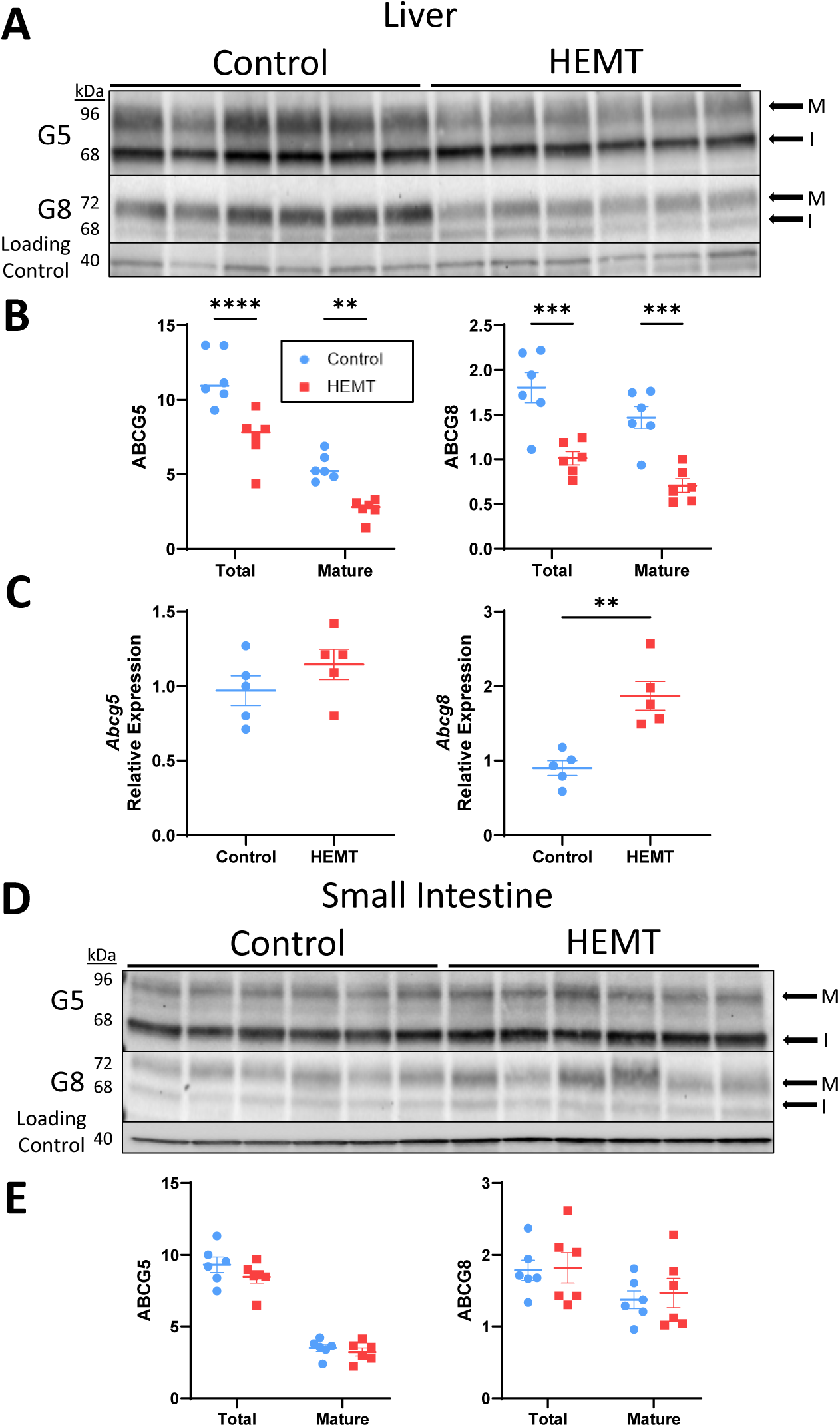
Effect of HEMT on G5G8 *in vivo*. Female mice were treated with HEMT by oral gavage for 5 days, anesthetized four hours following the last dosage, and tissues dissected following a 30 min basal bile collection. **A)** Tissue homogenates were prepared from liver and analyzed by SDS PAGE and immunoblotting for the abundance and form of G5 and G8. B) Densitometric analysis of G5 and G8 total and mature signals normalized to a recurrent, cross-reacting non-specific protein used as a loading control. **C)** Relative expression of Abcg5 and Abcg8 were analyzed by qPCR. **D, E)** Tissue homogenates prepared from the duodenum were analyzed as in A and B. Data are mean ± SEM and analyzed by students t-test **P<0.01, ***P<0.001, ****P<0.0001.

Consistent with a lack of toxicity, body weight did not differ between control and HEMT-treated mice (**Fig 8A**). Similarly, no differences were appreciated in plasma cholesterol between groups. While total bile flow did not differ between groups, HEMT-treated mice had reduced biliary secretion of bile acids, phospholipids, and cholesterol (**Fig 8B**). We also analyzed ABCB4 and ABCB11 levels in liver (**Fig S6**). Messenger RNA did not differ between groups. However, we did observe a modest reduction in ABCB11 protein.

**Figure 8:**
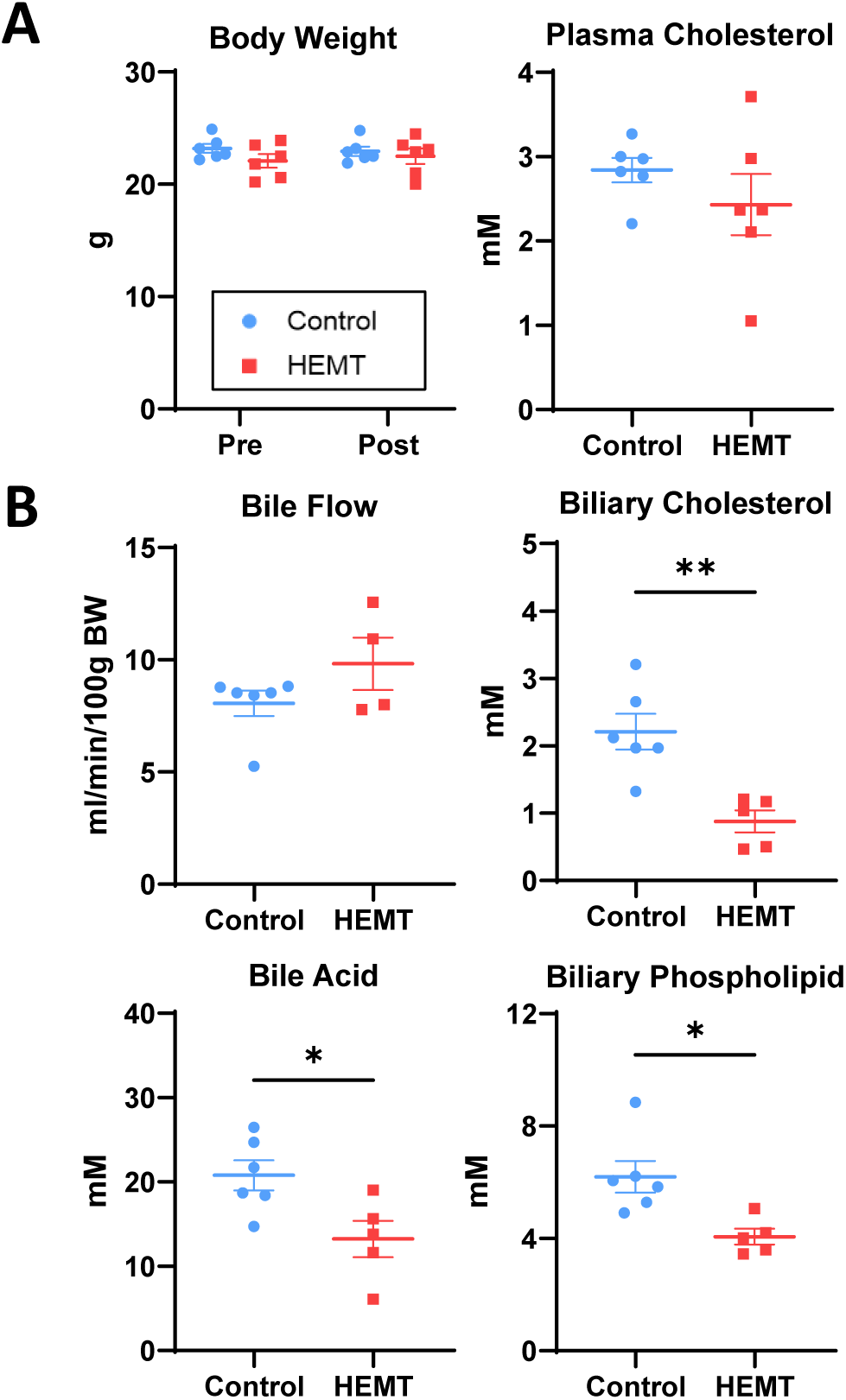
Plasma and biliary lipids in control and HEMT-treated mice. **A)** Body weight was determined pre- and post-treatment. Post-treatment total plasma cholesterol was determined by an enzymatic colorimetric assay. **B)** Basal bile was collected for 30 min following a 4 hour fast beginning at lights-on and after the final dose of carrier or HEMT. Bile flow was determined gravimetrically. Biliary lipid composition was determined by enzymatic colorimetric assays. Data are mean ± SEM and analyzed by students t-test, *P<0.05, **P<0.01.

Reductions in biliary lipid secretion commonly result in liver injury. To determine if the mice developed steatosis or fibrosis following HEMT treatment, livers were weighed and formalin-fixed for tissue staining with H&E and Picrosirius Red. Total liver weight liver weight to body weight ratio were increased in HEMT-treated mice (**Fig 9A**). Hepatic triglycerides increased 67% following HEMT administration. However, hepatic total and unesterified cholesterol were unaffected. H&E staining of liver sections revealed that there is an increase in the presence of vacuolar structures in the HEMT-treated mice, consistent with lipid droplet accumulation (**Fig 9B**). Picrosirius Red staining revealed a diffuse accumulation of collagen fibers across the liver in HEMT-treated mice when compared to the controls (**Fig 9C**). This is further supported by the increase in the relative expression of *Col1a1* and *Col1a2* mRNAs in HEMT treated mice (**Fig 9D**). However, alanine aminotransferase did not differ between groups following treatment. HEMT administration in this model did not induce ER stress, analyzed by messenger RNA of *Grp78* and *Atf4* (**Fig S6**). Collectively, these data suggest early stages of steatosis and fibrosis following 5-day administration of HEMT in female mice.

**Figure 9:**
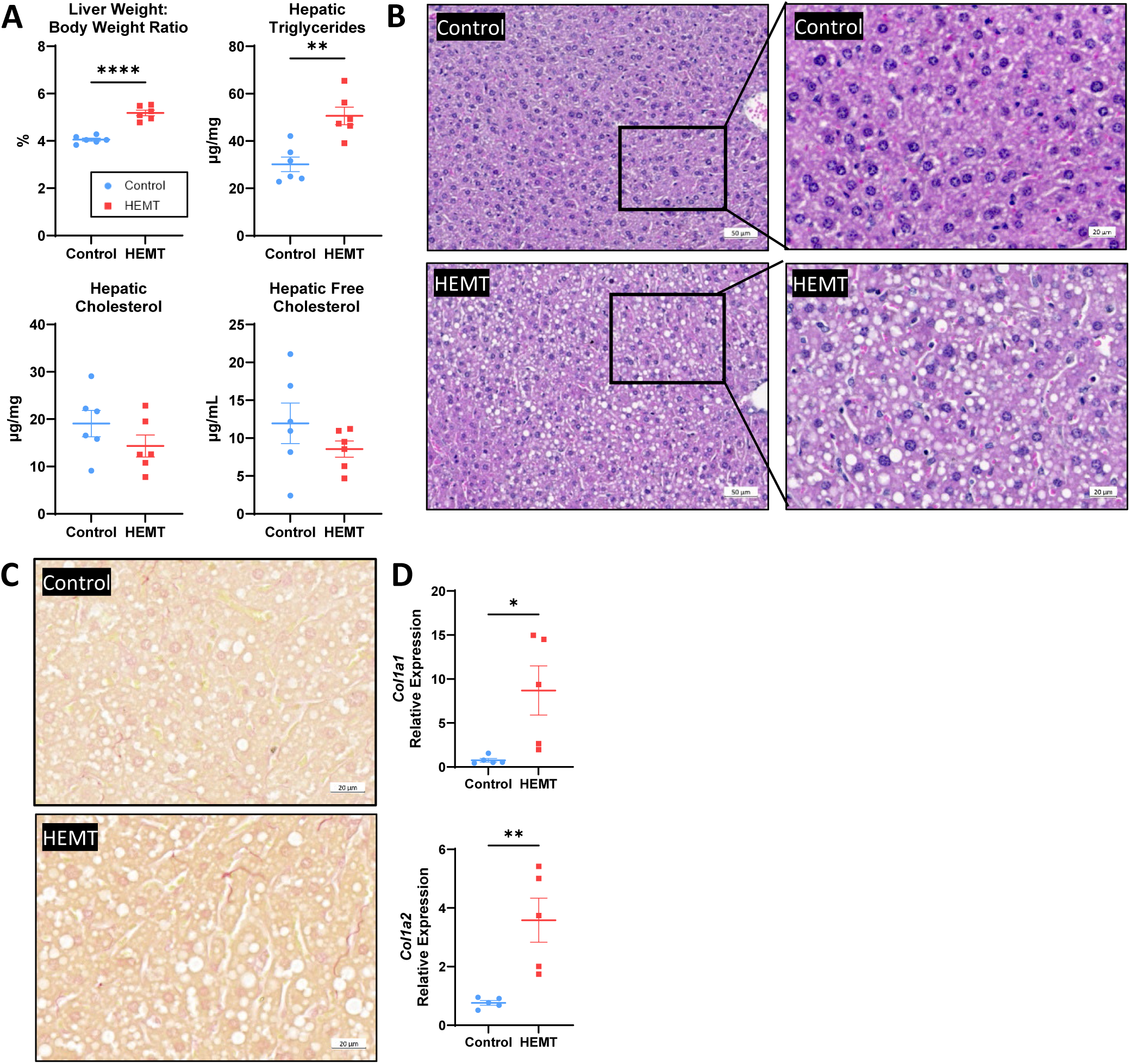
HEMT-induced steatosis and fibrosis in the liver. **A)** Liver weight to body weight ratio was calculated at the termination of the treatment. Hepatic total cholesterol, free cholesterol, and triglycerides were determined in liver extracts by enzymatic colorimetric assay. Liver sections were stained for H&E (**B**) and Picrosirius Red (**C**) for histological assesment. **D)** Relative expression of *Collagen1a1* and *Collagen1a2* analyzed by qPCR. Data are mean ± SEM and analyzed by students t-test *P<0.05, **P<0.01, ***P<0.001, ****P<0.0001.

## Discussion

The major findings of the present study are that HEMT can directly or indirectly affect the abundance, form, and subcellular localization of the wild type G5G sterol transporter in hepatocytes. *In vivo*, the reduction in G5 and G8 protein correlated with a reduction in biliary cholesterol secretion. Given the prominent role of G5G8 in hepatobiliary cholesterol transport, the reduction of the transporter abundance is likely causative for reduced cholesterol secretion. Beyond G5G8, biliary lipid secretion was generally reduced and may contribute to liver dysfunction in experimental models of CF and potentially PwCF treated with modulator therapies.

### HEMT disrupt G5G8 localization and activity

The rationale for this line of research was based on prior reports of the impact of correctors on mutants of ABCB4, ABCB11, and ABCG2 (31, 32, 38). These studies suggest that HEMT may broadly interact with ABC transporters and potentially be repurposed for disease due to selected loss of function mutations. Indeed, we observed changes in wild-type G5 and G8 abundance in HepG2 hepatocytes following HEMT treatment, indicating either a direct or indirect effect of HEMT on G5G8 and expanding the number of HEMT-ABC transporter interactions (**Fig 1**). However, the interaction with wild-type G5G8 does not appear to be beneficial *in vitro* or *in vivo*.

The appearance and further induction of the HMW form of G5 by HEMT in HepG2 cells is a novel observation. We have not observed this in prior *in vitro* or *in vivo* studies, even with very high levels of protein expression using adenoviral vectors (9, 35). This suggests that the appearance of this form may be an artifact of cell culture; however, prior studies were performed in heterologous systems. This is the first time our group has expressed human G5 and G8 in human hepatocytes. G5 contains a C-terminal epitope tag, but this has not interfered with maturation or trafficking to the apical surface with mouse orthologs of either G5 or G8 (35). Attempts to generate stable cell lines expressing untagged G5 and G8 have failed in multiple cell lines using both mouse and human constructs (unpublished observation). In addition, the presence of the C-terminal myc epitope on G5 blocks sterol transport into bile when expressed via adenoviral vector (unpublished observation). In this and prior studies, stable expression of tagged G5 and G8 has been readily achieved. We speculate that this is due to G5G8 activity, depletion of cellular cholesterol, and cell death. Consequently, we developed the inducible line for future studies that aim to investigate G5G8 activity *in vitro*. Using these cells, we also observed the appearance of the HMW form of G5 (**Fig S1**). While the biological significance of this form of G5 remains unclear, formal possibilities for its appearance and induction include formation of a G5 homodimer or heterodimer with a yet to be identified protein.

Redistribution of G8 following HEMT treatment suggests that G5G8 is removed from the apical surface or retained in a yet to be determined intracellular compartment prior to reaching the canalicular domain. The concentrations used in these experiments are consistent with the published literature in HEK and other cell types. None the less, we observed significant morphological differences as the highest dose of HEMT and increased expression of some markers of ER stress (**Fig 2, S2**). We previously published that G5G8 is destabilized in mouse models that exhibit ER stress and can be restored with its resolution (39, 40). Dilution experiments establish that this redistribution can be observed at lower concentrations of HEMT in the absence of morphological changes and elevated indicators of ER stress (**Fig 3, S2**). Given that greater than 90% of the signal for G5 is in the immature form in immunoblotting experiments, it is not possible to image the mature form of G5 in our system. Thus, we infer that G5G8 is intracellular. However, a second possibility is that HEMT treatment disrupts the heterodimer and G5G8 is no longer present as a complex.

We identified 5 and 7 Class II mutants of G5 and G8, respectively, using maturation as a bioassay for maturation competency in HuH7 cells (**Fig 5**). These mutants also failed to mature in the HEK system, where HEMT failed to restore maturation to any of the tested mutants tested at concentrations known to affect the native complex and rescue other ABC transporters in HEK cells (**Fig 6**). A major limitation of our study is that we did not test all clinically confirmed sitosterolemia missense mutants. Moving forward we propose to use our Rhapsody analysis to predict which mutants are most likely to be rescued by focusing on those which reside at positions with greater levels of tolerance to amino acid substitutions.

### HEMT, hepatobiliary function, and CFHBI

The advent of HEMT and the ability to rescue CF-causing alleles in CFTR has revolutionized pharmacotherapy for PwCF. Long-term HEMT administration in PwCF (NCT04038047) results in decreased levels of sputum neutrophil elastase activity, calprotectin, IL-1β, and IL-8, all of which are commonly used markers of neutrophil inflammation and though to contribute to the reduction is ppFEV1 (percent predicted forced expiratory volume in 1 second) and respiratory symptom improvements (41). Most notably, HEMT treatment has significantly increased the life expectancy of PwCF from 39 years in 2010 to a projected 65+ years in 2025 (42).

Aside from respiratory symptoms, there is a wide array of phenotypes associated with CF. Hepatic complications of CF have been well-documented, but as a secondary concern prior to the development of HEMT. CFHBI is prevalent in 30-50% of PwCF and accounts for 5% of CF-related deaths (43). CFHBI consists of phenotypes including, but not limited to, cholestasis, altered hepatobiliary composition, common bile duct stenosis, biliary cirrhosis, and portal hypertension (44, 45). Phenotypes of portal hypertension such as obliterative portal venopathy, nodular regenerative hyperplasia, and incomplete septal cirrhosis have been coined as porto-sinusoidal vascular disease specific to PwCF since it presents differently than other liver disease etiologies (46). Further, drug-induced liver injury (DILI) is an issue for some PwCF. These patients are recommended to take lower than standard doses of HEMT (47). Researchers investigated the PROMISE clinical trial (reviewed in (41)) and found that overall GI-related symptoms (constipation, abdominal pain, bloating, etc.) as well as fecal markers of inflammation were reduced (48). In contrast, PwCF under the age of 20-year demonstrated increased liver stiffness and altered bile acid metabolism following 6-month HEMT treatment (49). It is unclear if the increase in CFHBI is a late manifestation of CF or if HEMT contribute to these phenotypes in PwCF. Therefore, this project also investigated the potential impact of HEMT on wild-type G5G8 and hepatobiliary function.

Reductions in both G5 and G8 were observed as well as biliary cholesterol secretion, indicating that HEMT compromised G5G8 *in vivo* under the conditions of the present study (**Fig 7-8**). In addition to reduced biliary cholesterol secretion, phospholipids and bile acids were also reduced. We observed a trend towards reduced ABCB11 protein, but that apparent reduction failed to reach statistical significance. The antibodies we tested for ABCB4 failed our quality control, but there was no change in the abundance of mRNA for either transporter (**Fig S5**). While biliary lipids are reduced, the potential impact on the abundance of wild-type phospholipid and bile acid transporters in the mouse liver remains unknown.

Neither G5 nor G8 protein abundance was affected in the proximal small intestine (**Fig 7**). Given that HEMT were administered orally, the observed effect on hepatic G5G8 may be indirect and related to the observed indices of DILI. However, body weight and bile flow were unaffected, and we did not observe elevated markers of ER stress in the liver (**Fig S6**). It is important to note that each component of HEMT is metabolized in the liver by CYP3A4 and its metabolites are active (reviewed in (50)). Given the relative blood flow to the liver and intestine, it may be that concentrations of drug in enterocytes are insufficient to impact G5G8 in the intestine. However, mice lack a true ortholog to CYP3A4 and the metabolism of ETI in mice has not been reported to the best of our knowledge. Thus, the concentration of ETI and their active metabolites in the liver and intestine are unknown.

### Limitations and future directions

Limitations to our study include the use of a single sex of mice and the short duration of exposure. We selected female mice based on the sexual dimorphism in biliary cholesterol secretion, where females exhibit greater expression of G5G8 and biliary cholesterol secretion (2, 17). The short duration was deemed to be sufficient based on our *in vitro* observations and the primary goal of the study, which was to determine if the impact of HEMT on G5G8 and biliary cholesterol secretion. Looking beyond G5G8, HEMT are used in the setting of CF, throughout the lifespan, and in patients that may present with CFHBI. To advance our understanding of the impact of HEMT on CFHBI, future studies need to be conducted in mouse or other preclinical models of CF, in both sexes, and over a timeframe in which hepatobiliary phenotypes can be observed in the setting of CF. The implication of the present study is that HEMT may negatively impact hepatobiliary lipid secretion and contribute to CFHBI. Conversely, HEMT restore bile flow in the setting of CF. Additional studies will be required to assess the net which is recognized to be understudied in the CF field (51).

## Materials and Methods

### Establishment of HepG2 Stable Cell Lines

ABCG5 (NM_022436) was inserted into the open reading frame of pLenti-C-Myc-DDK-P2A (Origene, Rockville, MD) encoding C-terminal Myc and FLAG epitopes and the puromycin resistance gene downstream of an internal ribosomal entry site (IRES). ABCG8 (NM_022437) was inserted into the ORF of pLenti-C-Myc-DDK-IRES-Neo with a stop codon prior to the C-terminal epitopes and a neomycin resistance gene downstream of the IRES. Lentiviral particles were prepared by the manufacturer to titers > 4×10^7^ TU/mL. Human hepatoma (HepG2, ATCC #HB-8065) were seeded at 2×10^5^ in 24-well plates (Day 0) and transduced on Day 1 of culture with 7.5×10^5^ TU/well (MOI ∼35) of ABCG5-myc, ABCG8 or both lentiviral particles in media supplemented with polybrene (8µg/mL). For cells transduced with a particle encoding ABCG5-myc or ABCG8 only, empty viral particles were included such that all cells received equivalent viral loads. Selection media (puromycin 0.5µg/mL, 750µg/mL G418, or both agents) was added on Day 5 of culture. The selection media was replaced every 3 days. The cell cultures were expanded via passage into multiple 10cm plates and cryopreserved in freezing media consisting of 10% DMSO and 20% FBS in complete growth medium. Cell suspensions were aliquoted into cryovials and placed in a controlled rate freezing container filled with isopropanol. Vials were held at –80°C overnight and subsequently transferred to a liquid nitrogen cryostorage tank for long-term preservation. Expression of ABCG5-myc, ABCG8, or both transporters was confirmed by immunoblot analysis.

ABCG5 (NM_022436) was inserted into the open reading frame of pLV[Exp]-Puro-TRE encoding a puromycin resistance gene, upstream of a tetracycline response element (TRE). Enhanced green fluorescent protein was added into the open reading frame of pLV[Exp]-Puro-EF1α>mcherry encoding a puromycin resistance gene. Lentiviral particles were prepared by VectorBuilder manufacturer to titers > 10^8^ TU/mL. Already established ABCG8-only HepG2 cells were seeded at 2×10^4^ in 24-well plates (Day 0) and transduced on Day 1 of culture with 387.5 TU/cell (MOI = 25) of TRE-ABCG5 or EGFP in media supplemented with polybrene (8µg/mL). Selection media (puromycin 1µg/mL, 250µg/mL hygromycin) was added on Day 5 of culture. Cells were expanded, cryopreserved and inducible expression of ABCG5 was confirmed by addition of 10 µg/µL of doxycycline and immunoblot analysis.

### HEMT-Treatment in vitro

Following confirmation of maturation of both ABCG5 and ABCG8, analysis was limited to HepG2 cells stably expressing both ABCG5-myc and ABCG8. ETI (Ivacaftor, VX 770; Tezacaftor, VX 661; Elexacaftor, VX 445) were purchased from SelleckChem (Houston, TX) and stock solutions prepared (10 mM in DMSO). Tissue culture plates were coated with 250µg/mL Matrigel (Corning 356234) by dispensing the solution into the plate and gently swirling to ensure uniform coverage of the surface. Excess solution was aspirated, and the plates were incubated at 37°C for a minimum of 30 minutes for gel polymerization prior to cell seeding. HepG2 cells were seeded on Matrigel coated tissue culture plates, cultured to 90% confluence and treated with each HEMT (Ivacaftor, 10 µM; Tezacaftor, 10 µM; Elexacaftor 20 µM) individually or in combination. The impact of HEMT on total and mature G5 and G8 was determined by SDS-PAGE and immunoblot analysis.

### Immunofluorescence Microscopy

The subcellular localization of G5-myc and G8 was determined by indirect immunofluorescent microscopy as previously described with some minor modifications (14). HepG2 cells expressing G5-myc and G8 were seeded on Matrigel-coated glass coverslips (Day 0) and overlaid with Matrigel (Day 1) to induce polarization as evidenced by the formation of apical, canalicular-like structures. Under these conditions, apical structures are observed in 20-40% of adjacent cells by Day 3-4 of culture. Following treatment with control or HEMT-containing media, coverslips were fixed in methanol (100%) for 10 minutes at -20°C and washed with three changes of PBS. Coverslips were then incubated at 4°C in Buffer A (1% BSA in PBS) for 30 minutes. Coverslips were placed on parafilm in a humidified chamber and overlaid with 125µL of validated antibodies diluted in Buffer A (Myc, 1:50; G8, 1:50; Aminopeptidase N [APN, CD13], 1:100) and incubated overnight at 4°C. Coverslips were then washed with three changes of Buffer B (0.1% BSA in PBS). Conjugated secondary antibodies directed against mouse IgG (G5 and G8, Alexa Fluor 488) and rabbit IgG (APN, Alexa Fluor 568) were diluted in Buffer A (1:1000) and incubated for 60 minutes at room temperature protected from ambient light. Coverslips were washed with three changes of Buffer B and mounted on glass slides with a commercially available aqueous mounting media containing DAPI (Fisher Scientific P36931). Coverslips were sealed with nail polish and imaged on a Zeiss Axiovert microscope equipped with a 63X oil immersion objective. Channels were pseudocolored (G8, green; APN, red; DAPI, blue) and displayed individually and as merged RGB images.

### G5G8 Annotations and In Silico Saturation Mutagenesis

The PDB for G5G8 (8CUB) was loaded into PyMol platform. Domain and motif annotations were colored within the structure using data available for ABCG5 (Q9H222) and ABCG8 (Q9H221) in Uniprot. Uniprot IDs for each protein and the PDB ID for the G5G8 heterodimer crystal structure were entered into the online interface of Rhapsody. http://rhapsody.csb.pitt.edu/ Output files were downloaded within 48 hours and stored locally. All possible AA substitutions and the predicted likelihood of pathogenicity are plotted from blue (likely benign) to red (likely pathogenic). Results from Rhapsody, which incorporates structural data, were compared to those generated by PolyPhen2 and EVMutation.

### Liposomal Transfection in HuH7 and HEK293 Cells

Human HuH7 (JCRB Cell Bank #JCRB0403) hepatocytes cells were seeded (2.5 x 10^5^ cells/well) in 6-well plates (Day 0) and transfected (Day 1) with empty plasmids and/or plasmids encoding ABCG5, ABCG8 and their indicated loss of function mutants. Plasmids (3 μg total) were complexed to Lipofectamine 3000 (Fisher Scientific L3000015, 1/1, m/v) in serum free medium (Optimem) for 30 minutes and applied to cells in minimal media for 3 hours. Complete media was added and cells cultured for 24 hours. Lysates were prepared and analyzed for maturation of ABCG5 and ABCG8 by SDS-PAGE and immunoblot analysis.

Human Embryonic Kidney (HEK293, ATCC# CRL-1573) cells were seeded (2.5 x 10^5^ cells/well) in 6-well plates (Day 0) and transfected (Day 1) with empty plasmids and/or plasmids encoding ABCG5, ABCG8 and their indicated loss of function mutants. Plasmids (3 mg total) were complexed to Lipofectamine 3000 (Fisher Scientific L3000015, 1/1, m/v) in serum free medium (Optimem) for 15 minutes and applied to cells in 2 mL complete media for 24 hours. Cells were next treated with carrier or HEMT at the indicated concentration in serum free media (0.2% BSA) for 16 hours. Lysates were prepared and analyzed for maturation of ABCG5 and ABCG8 by SDS-PAGE and immunoblot analysis.

### Animal Care and Use

All animal procedures were approved by and performed under the supervision of the University of Kentucky Institutional Animal Care and Use Committee. The colony is maintained in a specific pathogen-free, temperature controlled (21°C) facility with 14:10 light/dark cycle. Mice were housed in individually ventilated cages with P.J. Murphy Coarse SaniChip bedding with free access to standard rodent diet (Teklad 2918) and water. Female mice (C57Bl6/J) strain #000664 were obtained from The Jackson Laboratory (Bar Harbor, ME) at 8 weeks of age. Following acclimatization, mice were maintained on a Western-Type diet (42% kCal milk fat, 0.2% w/w cholesterol, D12079B, Research Diets, New Brunswick, NJ) to increase G5G8-dependent biliary cholesterol secretion. Diets were initiated 7 days prior to HEMT treatment and throughout the remainder of the experiment. To facilitate fecal collections, mice were individually housed in cages fitted with wire bottoms with non-edible enrichment. Feces were collected over 3 days prior to and during the final 3 days of HEMT treatment.

Allometric dosing was used to calculate dosage of HEMT therapy in mice as previously published (32). Carrier (DMSO, 30µl) or VX770 (0.8mg/25g bw), VX661 (0.525mg/25g bw), and VX445 (1.05mg/25g bw) were delivered by oral gavage within one hour of lights-on for 5 days. On the final day of the experiment, basal bile was collected 4 hours following the final dose. Mice were anesthetized, and a midline incision was made to expose the liver and gallbladder. The common bile duct was ligated, the gallbladder fitted with PE10 tubing, and bile diverted into collection tubes. Basal bile was collected for 30 minutes. Following bile collection, mice were exsanguinated by cardiopuncture and plasma collected. Slices of the liver were fixed in 10% neutral buffer formalin or snap frozen in liquid nitrogen. Three, 5 cm segments of the proximal, medial, and distal small intestine were dissected snap frozen. Tissues and plasma were stored at –80°C until they were analyzed.

### Analysis of mRNA and Protein

The relative abundance of transcripts was determined by real-time PCR. RNA was isolated from ∼80mg of liver tissue using RNA Stat-60 (TEL TEST CS502: Fisher Scientific NC9489785) and purified using the Qiagen RNeasy Mini Kit (Qiagen 74106). 100ng of RNA was converted to cDNA using the iScript cDNA synthesis kit (BIO-RAD 170-8891), cDNA was diluted 1:30, and rtPCR performed with primer pairs directed towards the indicated transcript (Additional Files Table 1) and the SYBR Green detection system (Life Technologies 4364346). Data were normalized to the threshold cycle values for GAPDH and the mean of the indicated control group and expressed as fold-change by the ΔΔCT method. The relative abundance of Abcg5 and Abcg8 protein was determined by immunoblot analysis using validated antibodies developed in-house as previously described (Graf). Protein abundances were quantified using ImageLab software compared to the densities of a non-specific band present on the blot or β-actin used as a loading control. Antibodies can be found under Additional Files in Table 2.

### Analysis of Liver, Plasma, and Biliary Analytes

Bile flow was calculated volumetrically and expressed as λ per minute per 100g body weight. Hepatic lipids were extracted using the Folch method, dried and resuspended in 1% Triton X100. Hepatic, plasma, and biliary cholesterol content were determined using a commercially available colorimetric enzymatic assay (FujiFilm Wako 999-02601). Hepatic and plasma triglycerides were determined using a commercially available colorimetric enzymatic assay (FujiFilm Wako 994-02891, 990-02991). Total biliary phosphatidylcholine was determined using a commercially available colorimetric enzymatic assay (FujiFilm Wako 997-01801). Bile was diluted 20-fold and total bile acids measured using a previously published enzymatic assay using sodium taurocholate (Sigma T4009) as a standard and hydroxysteroid dehydrogenase (Worthington Biochemical LS004910), β-nicotinamide dinucleotide (Sigma N1511) in a buffer composed of glycine (1M), hydrazine sulfate (4M), and EDTA (0.02M). The reaction was monitored at 340 λ after 1 hour of incubation at room temperature. ALT assay performed with plasma samples using the commercially available ALT Assay (CataChem C164-0A)

### Fecal Neutral Sterol ad GC-MS

Fecal samples from mice were collected, dried, and manually ground using a mortar and pestle. 13mm x 100mm threaded glass test tubes with PTFE lined caps were labeled for each sample. Each test tube was then spiked with 100µL of internal standard (5α-cholestane) stock solution (0.1mg/mL) and dried down by N_2_ gas. Feces (75mg) were weighed into each test tube by sample. 200µL 50% potassium hydroxide and 2mL 95% ethanol were added to each sample, capped and vortexed. Samples were saponified by incubation in a water bath at 60°C for 3 hours. Samples were vortexed every 45 minutes. Samples were then allowed to cool to room temperature. 2mL n-hexane was added followed by 2mL H_2_O to induce phase separation. The upper organic layer was removed and placed into a separate vial. Derivatization occurred by pipetting 100µL of the organic layer into a new 13mm x 100mm test tube. The extract was dried down by N_2_ gas. 30µL MSTFA was added to each test tube, and the sample was derivatized by heat block for 45 minutes at 95°C. After derivatization, the samples were removed from the heat block and allowed to cool at room temperature. 70µL ethyl acetate was added to each sample. Each sample was then vortexed and added to a GC-MS vial for analysis. A Graf Lab-developed MRM method was employed for GC-MS analysis.

### Histology

Liver tissues were fixed in a 10% formalin solution and paraffin embedded for sectioning of the tissue and placed on slides for staining. For Hematoxylin and Eosin staining, slides were deparaffinized in xylene and rehydrated in 100% and 95% ethanol and water. 1% Hematoxylin and 1% Eosin dye were used to stain cell nuclei and cell cytoplasm for 5 and 3 minutes, respectively. The same deparaffinization and rehydration steps were done for Picrosirius Red staining. 0.5g of Picrosirius Red was added to 500mL of saturated picric acid and was used to stain collagens I and III for 1 hour. Slides were dipped in acetic acid diluted at 1:200 and rehydrated with decreasing percents of ethanol and water. Coverslips were mounted on top of slides with Permount Mounting Medium (Fisher Scientific SP15-100).

### Statistical Analysis

Statistical analyses were conducted using GraphPad Prism (version 7.00). Results are expressed as mean ± SEM. Data were analyzed by Student’s t-Test where pre- and post-measures were considered, 2-way ANOVA with repeated measured was used with treatment and time as factors in the model. Differences were considered significant at P < 0.05.

## Acknowledgements

This research was supported by the National institutes of Health 5R01DK113625 (GAG), GM131732 (JLB) and the Cystic Fibrosis Foundation 009978H225 (MGC)

