## Supplemental Figures for "The Impact of Highly Effective Modulator Therapies on the ABCG5 ABCG8 Sterol Transporter and Hepatobiliary Function"

### Figure S1: Inducible formation of the G5G8 transporter in HepG2 cells

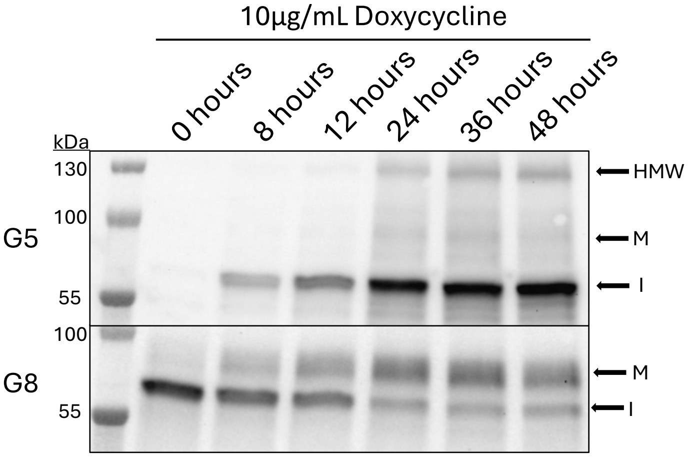



**Figure S1- Inducible expression of ABCG5 supports maturation of ABCG8 and the appearance of the mature and high molecular weight (HMW) forms of ABCG5 in HepG2 cells with constitutive expression of ABCG8.** HepG2 cells expressing G8 driven by the CMV promoter and G5 driven by a doxycycline-inducible promoter were treated with carrier or doxycycline (10ug /ml) containing media for 8 – 24 hours. Cell lysates were analyzed for the G5 and G8 abundance and form by SDS-PAGE and immunoblot analysis.

### Figure S2: ER Stress Analysis following HEMT administration *in vitro*

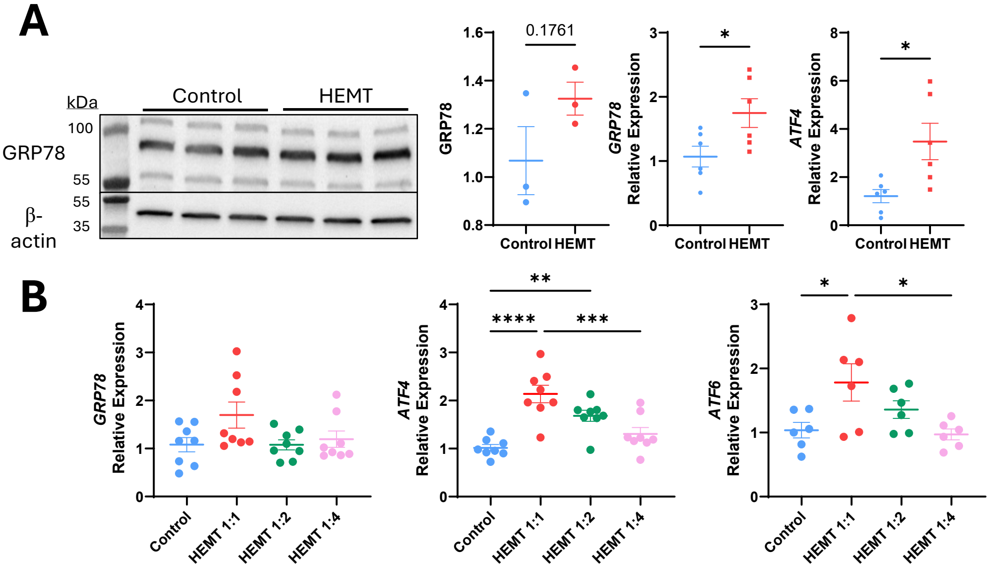



**Figure S2- HEMT administration induced ER stress in HepG2 cells unless diluted to a tolerable concentration. A)** HepG2 cells expressing G5 and G8 were treated with HEMT for 16 hours. Cell lysates were analyzed for GRP78 abundance by SDS-PAGE and immunoblot analysis. Densitometric analysis of GRP78 signals normalized to β-actin. Relative expressions of *GRP78* and *ATF4* were analyzed by qPCR. **B)** HepG2 cells were treated with dilutions of HEMT for 16 hours. Relative expressions of *GRP78, ATF4*, and *ATF6* were analyzed via qPCR.

**Figure S3 & S4- In silico saturation mutagenesis analysis by Rhapsody of ABCG5 (S2) and ABCG8 (S3).** Uniprot IDs for each protein and the PDB ID for the G5G8 heterodimer crystal structure were entered into the online interface of Rhapsody. http://rhapsody.csb.pitt.edu/ Output files were downloaded within 48 hours and stored locally. The solvent accessible surface area (SASA) is indicated by the horizontal ribbon along the top of the primary sequence. Beige boxes reflect amino acids buried within the structure for which positional data are not available. The single-letter amino acid (AA) code is listed along the left side of the heat map. The AA of the RefSeq is indicated in yellow. All possible AA substitutions and the predicted likelihood of pathogenicity are plotted from blue (likely benign) to red (likely pathogenic). The track along the bottom compares Rhapsody, which incorporates structural data, to PolyPhen2 and EVMutation predictions.

### **Fig S3** ABCG5 Rhapsody Pathogenicity Predictions

- PDB 8CUB: G5G8 Heterodimer
- Uniprot Q9H222: ABCG5
- Residues 1 – 186

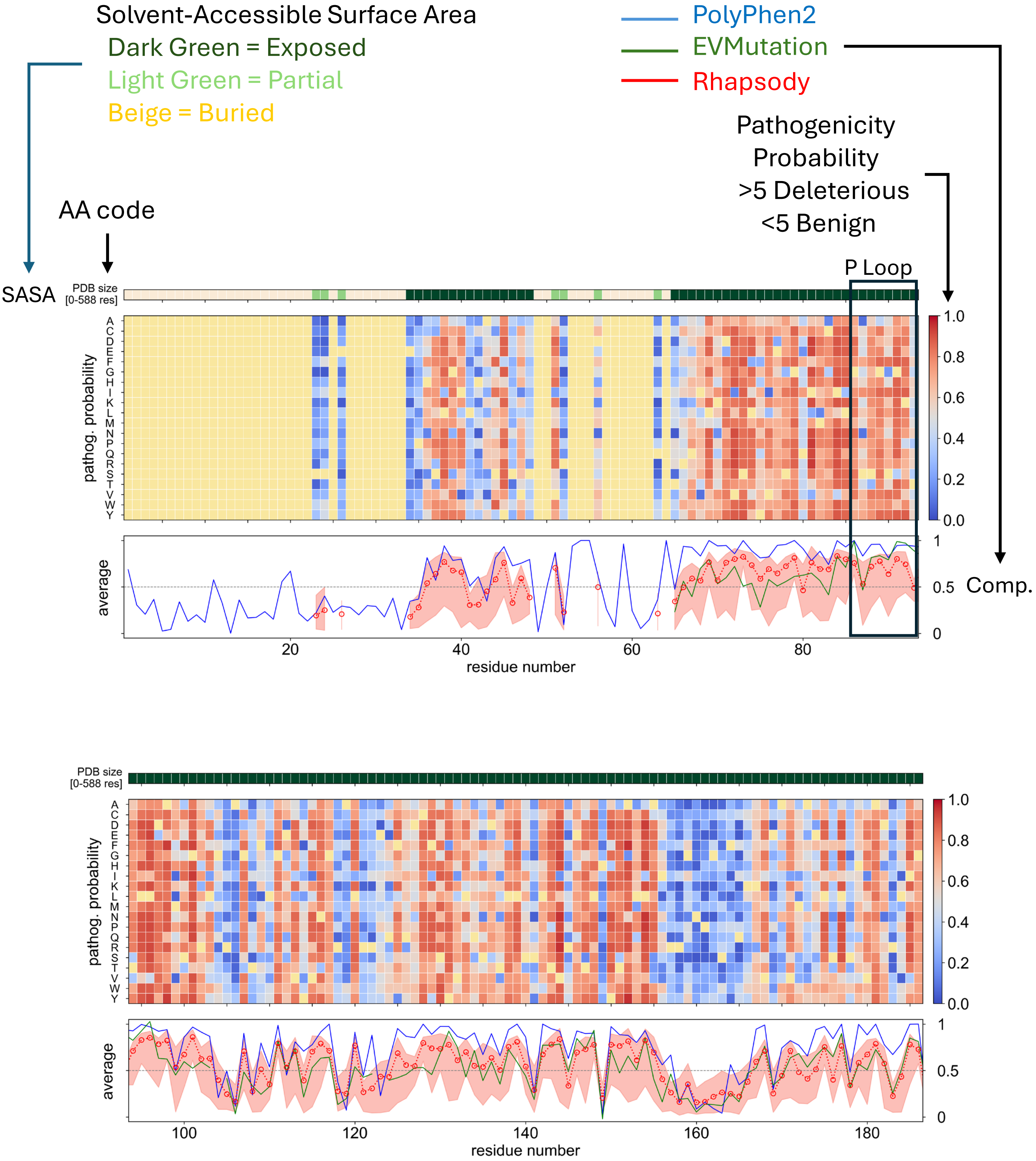

### **Fig S3 cont.** ABCG5 Residues 187 – 465

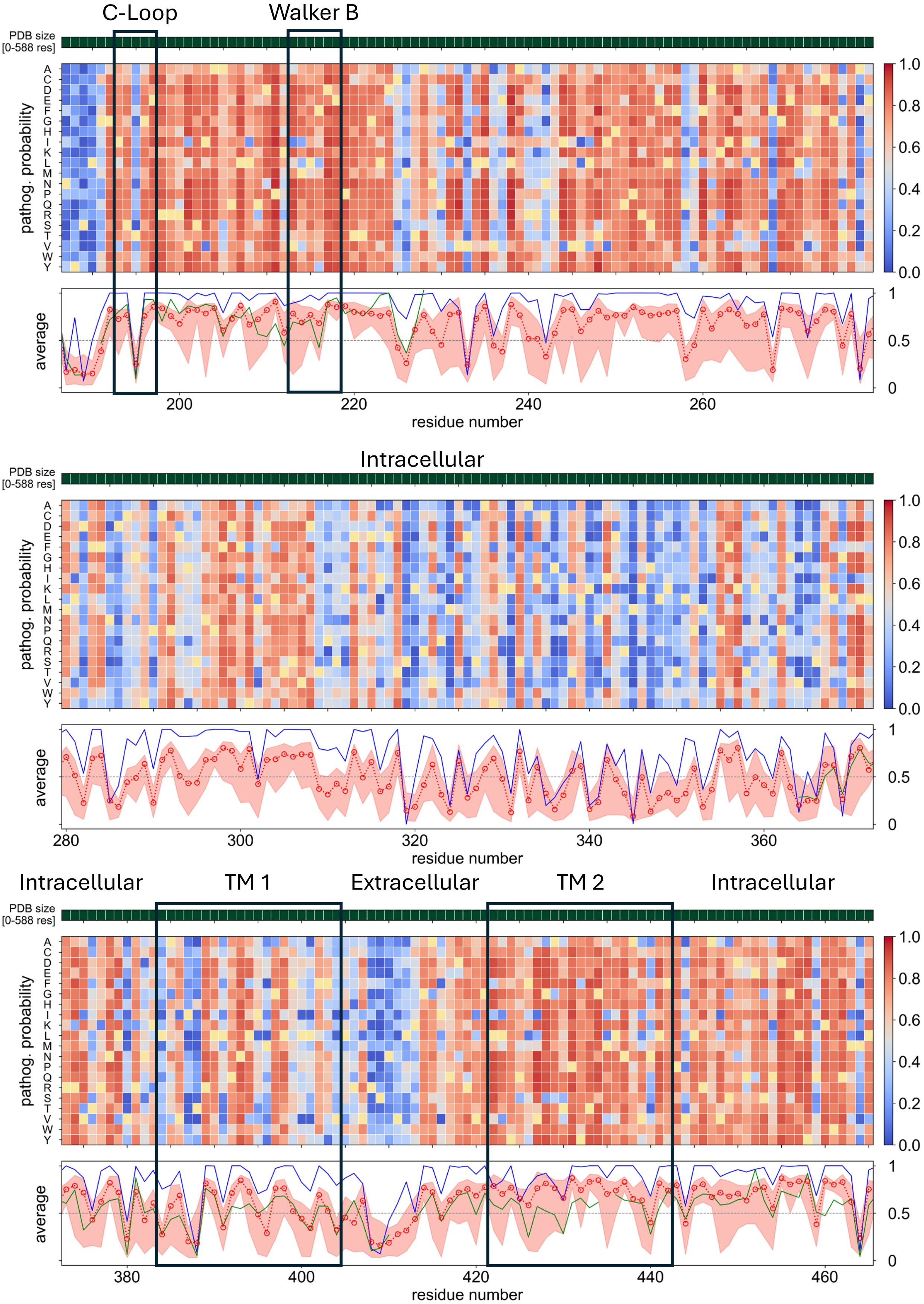

### **Fig S3 cont.** ABCG5 Residues 466 – 649

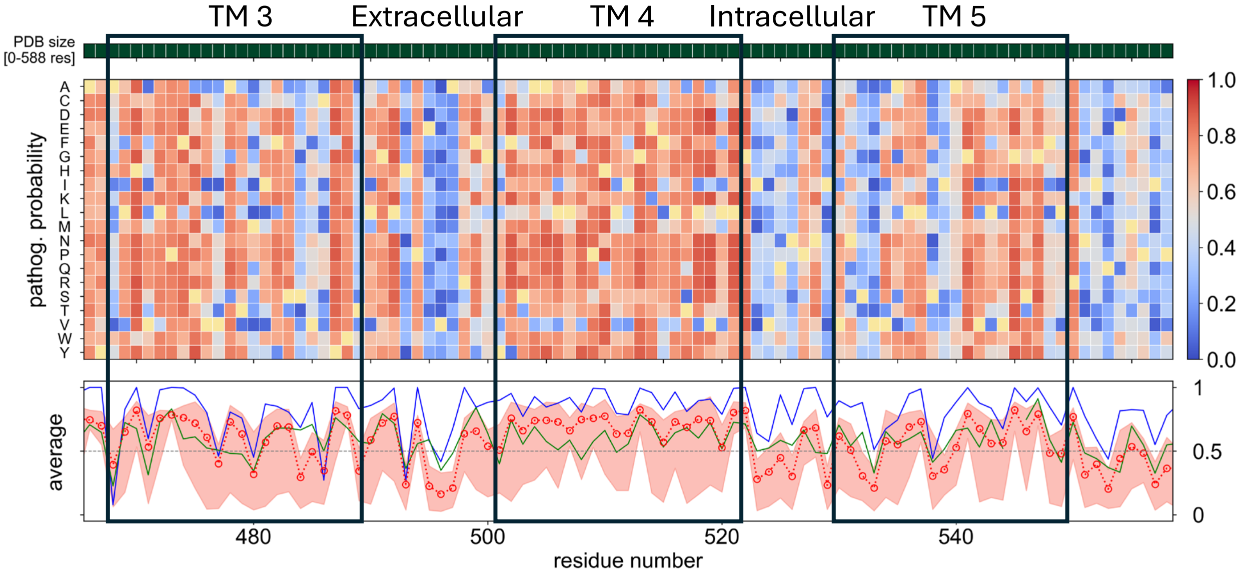



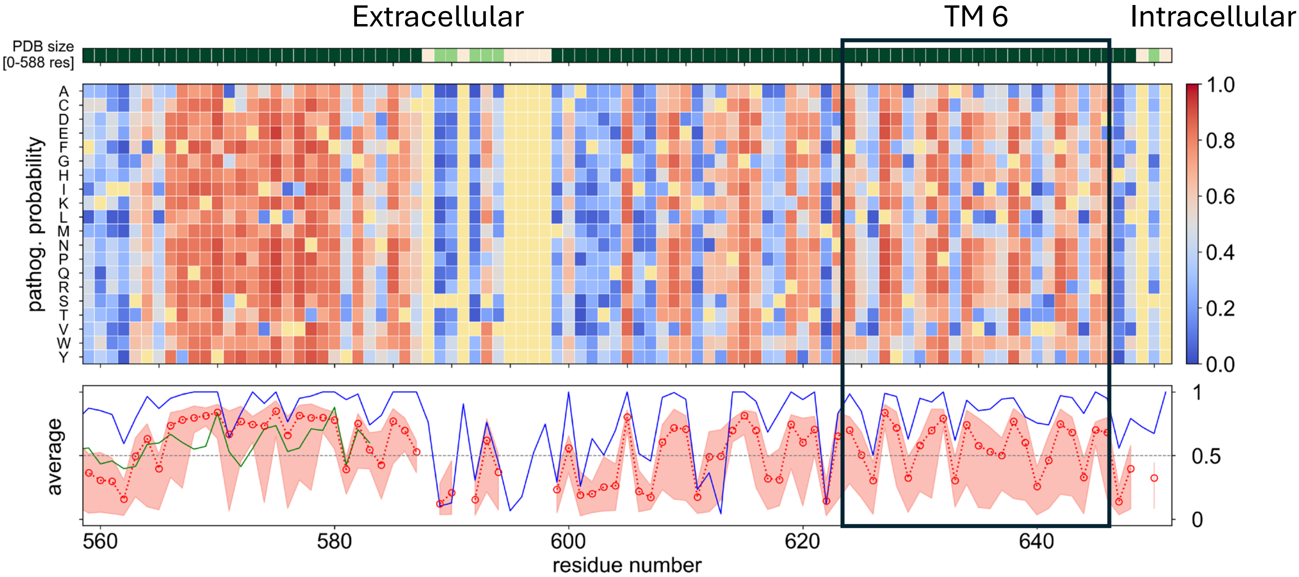

### **Fig S4** ABCG8 Rhapsody Pathogenicity Predictions

- PDB 8CUB: G5G8 Heterodimer
- Uniprot Q9H221: ABCG8
- Residues 1 – 193

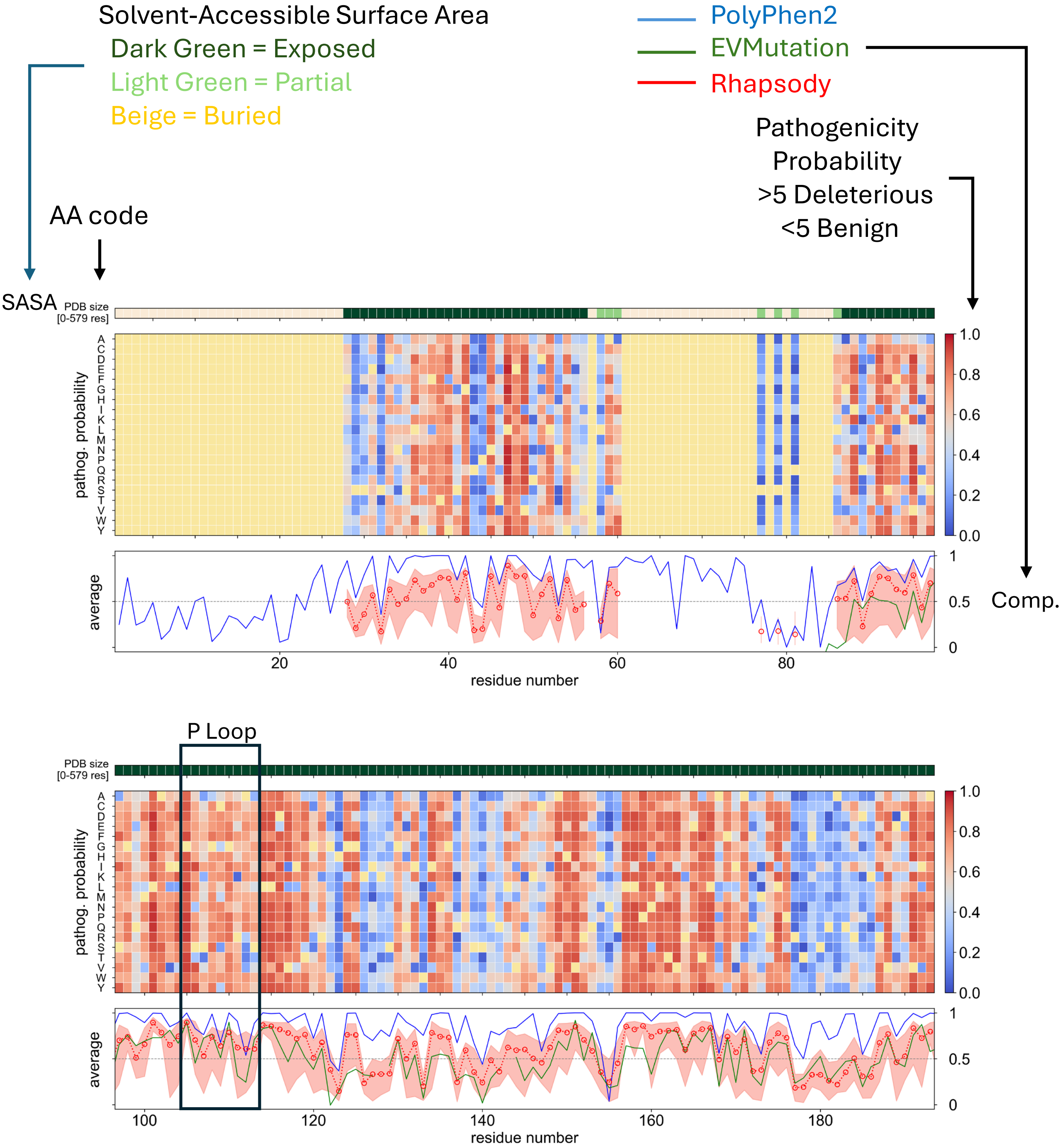

### **Fig S4 cont.** ABCG8 Residues 194 – 481

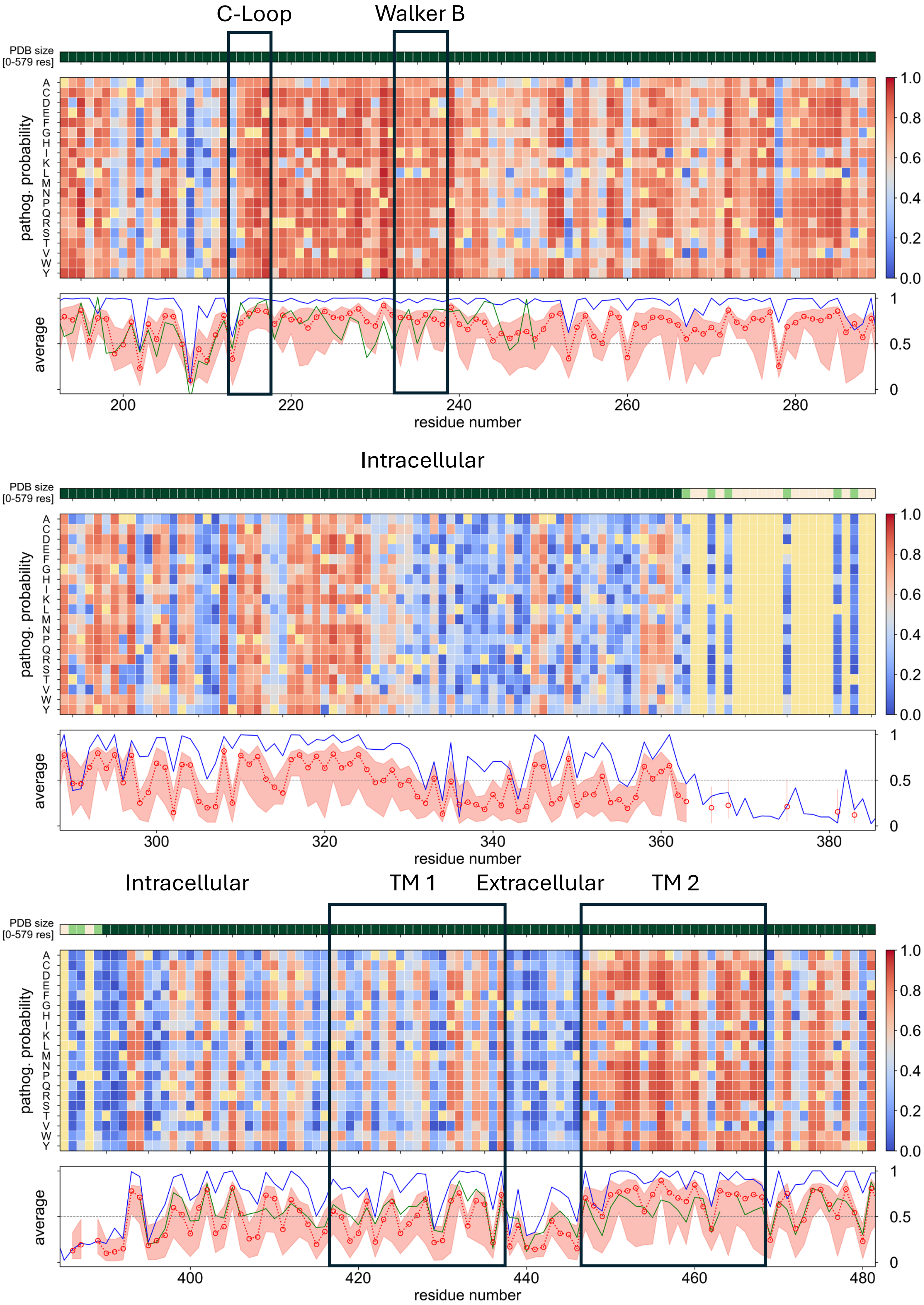

### **Fig S4 cont.** ABCG8 Residues 482 – 673

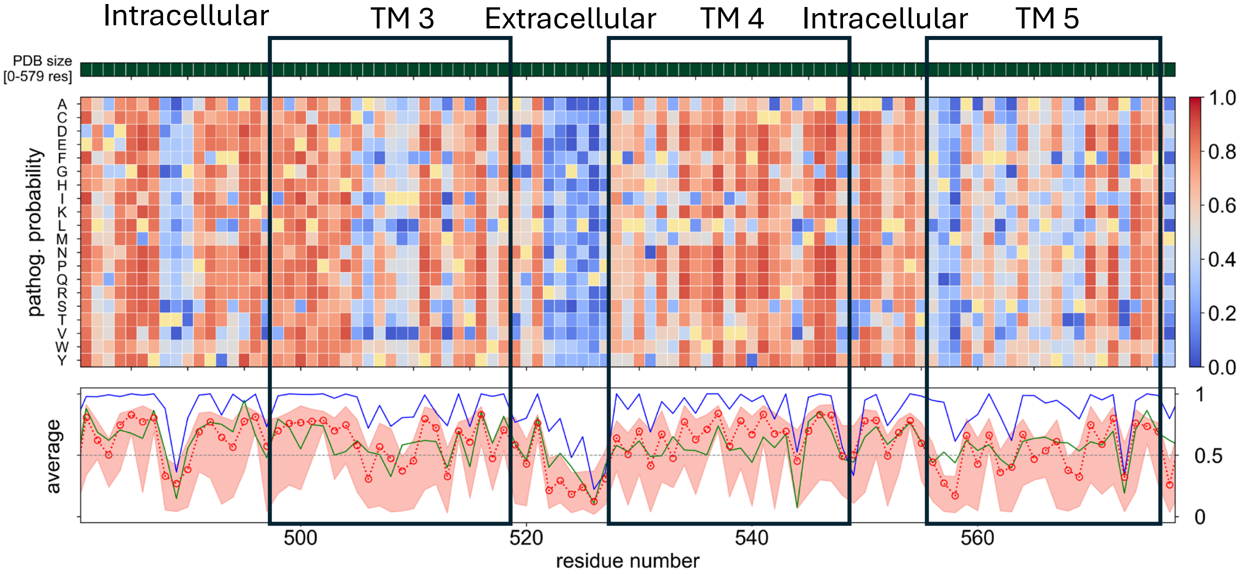


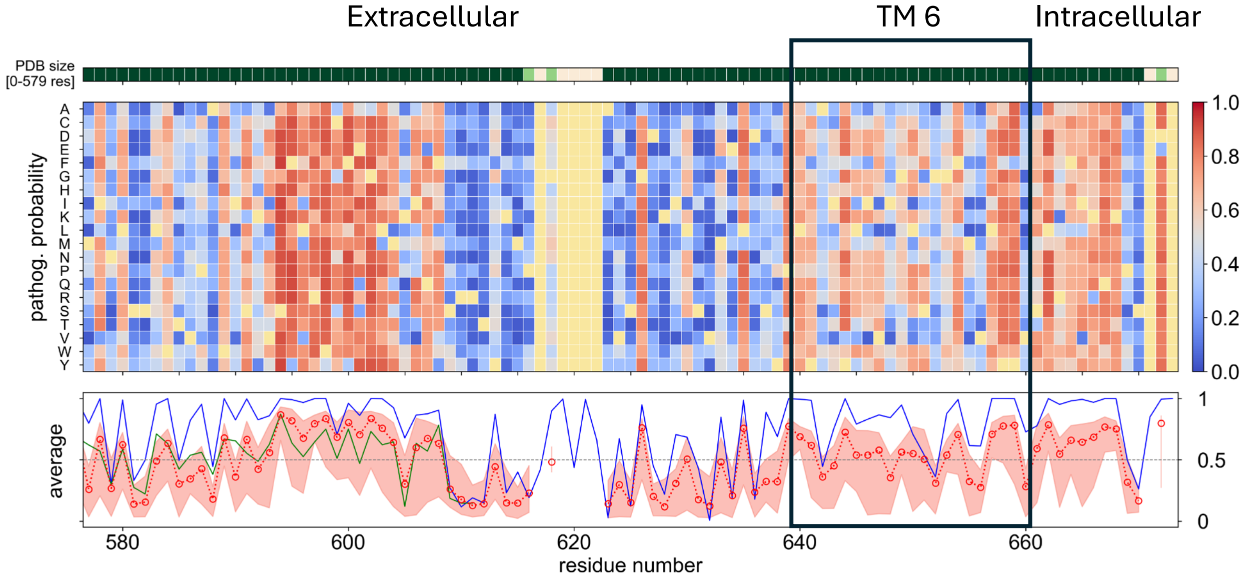

### Figure S5: Effect of HEMT on ABCB4 & ABCB11

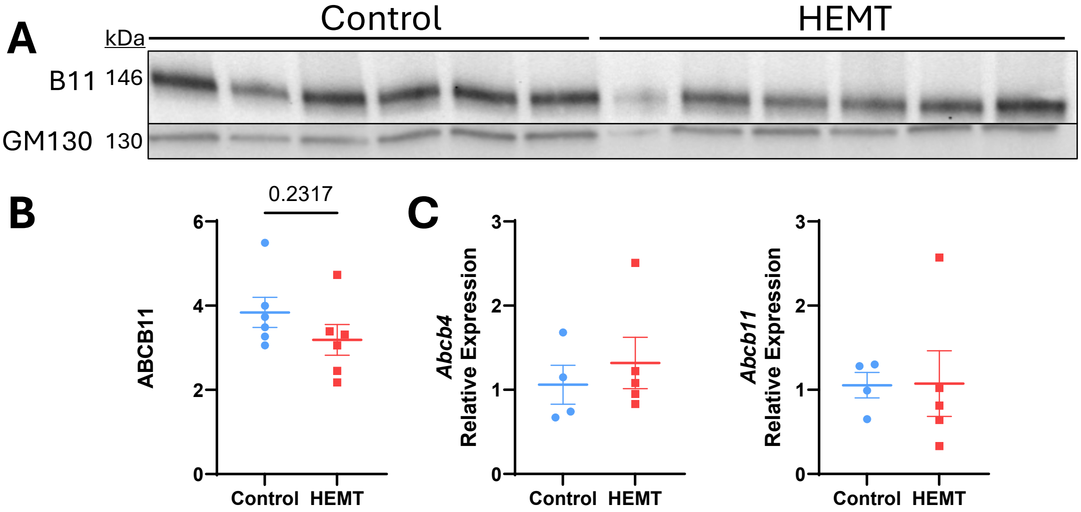



**Figure S5: Effect of HEMT on ABCB11 *in vivo*.** Female mice were treated with HEMT by oral gavage for 5 days, anesthetized four hours following the last dosage, and tissues dissected following a 30 min basal bile collection. **A**) Tissue homogenates were prepared from liver and analyzed by SDS PAGE and immunoblotting for the abundance of ABCB4 and ABCB11. Multiple antibodies directed against ABCB4 failed our quality control. **B**) Densitometric analysis of ABCB11 normalized to GM130 as a loading control. **C)** Relative expression of Abcb4 and Abcb11 were analyzed by qPCR. Data are mean ± SEM and analyzed by students t-test.

### Figure S6: ER Stress Analysis following HEMT administration *in vivo*

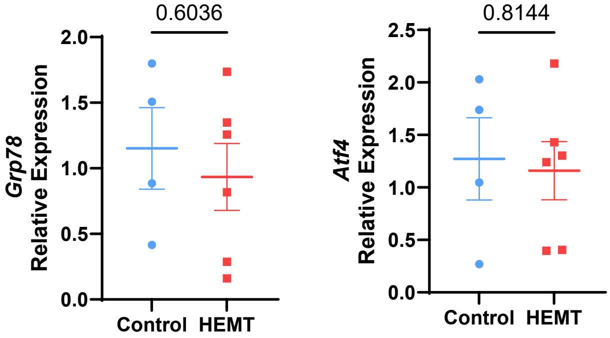


**Figure S6- HEMT administration did not induce ER stress in mouse livers. A)** Female mice were treated with HEMT by oral gavage for 5 days, anesthetized four hours following the last dosage, and tissues dissected following a 30 min basal bile collection. Tissue homogenates were prepared from liver. Relative expression of ER stress markers were analyzed by qPCR.
