## Supplemental Information for "The Impact of Highly Effective Modulator Therapies on the ABCG5 ABCG8 Sterol Transporter and Hepatobiliary Function"

Supplementary Table 1

| **Primer Sequences** | | | |
| --- | --- | --- | --- |
| **Gene** | **Accession Number** | **Forward Primer** | **Reverse Primer** |
| GAPDH | NM_008084 | 5’-CTCATGACCACAGTCCATGCCA-3’ | 5’-GGATGACCTTGCCCACAGCCTT-3’ |
| Abcb4 | M_008830.1 | 5’-CTTGAGGCAGCGAGAAACG-3' | 5’-GGTTGCTGATGCTGCCTAGTT-3' |
| Abcb11 | NM_001363492.1 OR NM_021022.3 | 5’-CTTCGTCCCTTGCTCCTATTC-3' | 5’-CATTCACTCTCGGGCTCTTTAC-3' |
| Abcg5 | NM_031884.2 | 5’-TGGATCCAACACCTCTATGCTAAA-3' | 5’-GGCAGGTTTTCTCGATGAACTG-3' |
| Abcg8 | NM_001286005.1 OR NM_001347418.1 OR NM_026180.3 | 5’-TGCCCACCTTCCACATGTC-3' | 5’-ATGAAGCCGGCAGTAAGGTAGA’3’ |
| Collagen 1A1 | NM_007742.4 | 5’-TTGATCCAGAAGGACCTTGTTTG-3' | 5’-CCTCAGGGTATTGCTGGACAA-3' |
| Collagen 1A2 | NM_007743.3 | 5’-GCAGGTTCACCTACTCTGTCCT-3' | 5’-CTTGCCCCATTCATTTGTCT-3' |

Add ER stress oligos

Supplementary Table 2

| Target Protein | Apparent Molecular Weight (kDa) | Host Species | Clonality | Dilution | Catalog Number | Vendor |
| --- | --- | --- | --- | --- | --- | --- |
| B-Actin | 42 | Mouse | Monoclonal | 1:1000 | A5441-100UL | Sigma Alrich |
| Abcg5 | 76+ | Chicken | Polyclonal | 1:15000 | | |
| Myc-tag | 76+ | Mouse | Monoclonal | 1:1000 | #2276 | Cell Signaling |
| Abcg8 | 72 | Mouse | Monoclonal | 1:1000 | 102201-420 | Novus Biologicals |
| Aminopeptidase (APN, CD13) | 150 | Rabbit | Polyclonal | 1:100 | 14553-1-AP | ProteinTech |
| Anti-mouse HRP | | Goat | Polyclonal | 1:10000 | 31430 | Invitrogen |
| Anti-mouse IgG Alexa Fluor 488 | | Goat | Polyclonal | 1:1000 | A-11001 | Invitrogen |
| Anti-rabbit IgG Alexa Fluor 568 | | Goat | Polyclonal | 1:1000 | A-11011 | Invitrogen |

Add B11 and GRP78 abs

Supplementary Table 3

| Target concentrations (ng/µl) | Fold dilution required | Starting concentration to use for dilution (ng/µl) | Volume standard mix (µl) | Volume chloroform (µl) | Volume (µl) ISTD (ISTD concentration of 100 ng/µl (0.1mg/ml)) |
| --- | --- | --- | --- | --- | --- |
| 100 | 1.67 | 166.67 | 600 | 350 | 50 |
| 50 | 2 | 100 | 500 | 450 | 50 |
| 20 | 2.5 | 50 | 400 | 550 | 50 |
| 10 | 2 | 20 | 500 | 450 | 50 |
| 5 | 2 | 10 | 500 | 450 | 50 |
| 2 | 2.5 | 5 | 400 | 550 | 50 |
| 1 | 2 | 2 | 500 | 450 | 50 |
| 0.5 | 2 | 1 | 500 | 450 | 50 |

Supplementary Table 4

| Compound name | Precursor Ion | MS1 resolution | Product ion | MS2 resolution | Dwell | Collision Energy |
| --- | --- | --- | --- | --- | --- | --- |
| Coprostanol | 460 | Wide | 370 | Wide | 80 | 10 |
| Coprostanol | 460 | Wide | 355 | Wide | 80 | 5 |
| Coprostanol | 460 | Wide | 257 | Wide | 80 | 5 |
| Cholesterol | 458 | Wide | 368 | Wide | 80 | 15 |
| Cholesterol | 458 | Wide | 255 | Wide | 80 | 10 |
| Cholesterol | 458 | Wide | 201 | Wide | 80 | 15 |
| 5a-Cholestane | 372 | Wide | 357 | Wide | 80 | 5 |

| Compound name | Precursor Ion | MS1 resolution | Product ion | MS2 resolution | Dwell | Collision Energy |
| --- | --- | --- | --- | --- | --- | --- |
| Campesterol | 472 | Wide | 457 | Wide | 80 | 10 |
| Campesterol | 472 | Wide | 382 | Wide | 80 | 5 |
| Campesterol | 472 | Wide | 343 | Wide | 80 | 10 |
| Lathosterol | 458 | Wide | 353 | Wide | 80 | 15 |
| Lathosterol | 458 | Wide | 229 | Wide | 80 | 10 |
| Lathosterol | 458 | Wide | 213 | Wide | 80 | 5 |

| Compound name | Precursor Ion | MS1 resolution | Product ion | MS2 resolution | Dwell | Collision Energy |
| --- | --- | --- | --- | --- | --- | --- |
| B-Sitosterol | 486 | Wide | 471 | Wide | 80 | 10 |
| B-Sitosterol | 486 | Wide | 396 | Wide | 80 | 10 |
| B-Sitosterol | 486 | Wide | 381 | Wide | 80 | 10 |
| Stigmasterol | 484 | Wide | 469 | Wide | 80 | 10 |
| Stigmasterol | 484 | Wide | 394 | Wide | 80 | 15 |
| Stigmasterol | 484 | Wide | 379 | Wide | 80 | 10 |
